# OsteoVision: an open-source AI toolkit for automated bone cell identification in human histology images

**DOI:** 10.64898/2026.12.18.775223

**Authors:** Gerry L. Koons, Leander van Eekelen, Salma Dammak, Thijs Maljaars, Peng Wang, Mani Diba, Sander C. G. Leeuwenburgh, Jeroen J. J. P. van den Beucken, Geert Litjens

## Abstract

Research on skeletal disease, bone regeneration, and sex differences relies on comparisons of osteoblast and osteocyte numbers between groups. These cells are seldom counted beyond small manual samples, and published counts differ between laboratories because identification criteria differ. We developed OsteoVision, an open-source toolkit that identifies osteoblasts and osteocytes in whole-slide images of decalcified bone stained with hematoxylin and eosin (H&E), the most common histological stain, and requires no programming. OsteoVision segments the bone, detects nuclei with a general-purpose deep-learning detector, and classifies each nucleus from its bone-surface distance and staining. We trained and evaluated this toolkit on 310 images of femoral head bone from 15 human donors (8 female, 7 male; ages 47–72), released with expert annotations as an access-controlled dataset. The detector localized most expert-marked osteoblasts and osteocytes (recall 0.61) at low precision (0.11). Among expert-matched detections, the classifier distinguished osteoblasts from osteocytes in donors it had not been trained on (leave-one-donor-out validation), with a mean per-donor area under the receiver operating characteristic curve of 0.97 (1 is perfect, 0.5 chance), and a balanced accuracy of 92% in three held-out donors. Staining features contributed more to this classification than bone-surface distance. In donor-clustered models of expert counts, osteoblast density was higher in females than males (rate ratio 1.46, small-sample 95% confidence interval 1.06–2.02, p = 0.024); sex effects on osteocyte density and age effects were nonsignificant. OsteoVision introduces automated, reproducible cell-level analysis to H&E-stained bone histology, and its annotated dataset provides a shared reference for future tools.

## 1. Introduction

Bone is continuously formed and resorbed by osteoblasts, osteoclasts, and the matrix-embedded osteocytes that regulate these processes (Koons et al., 2020). The number of these cells in a section is a primary measurement in bone histomorphometry and informs the assessment of age- and disease-related change in bone (Dempster et al., 2013; Parfitt et al., 1987) and the preclinical evaluation of biomaterials (Koons, 2025; Koons et al., 2020). In each of these uses, the question is a comparison of bone cell numbers between groups, such as patients and controls, treated and untreated bone, or females and males. Sex is increasingly recognized as a critical biological variable in biomaterials research (Koons, 2025), which adds sex to the comparisons of interest. A comparison of this kind is only as reliable as the counts behind it.

Cell counts in histological bone sections are not yet comparable between laboratories. Bone cells are identified by eye, and this identification is observer-dependent. Agreement between observers in bone histomorphometry is variable (Bharadwaj et al., 2025; Jørgensen et al., 2026), and two trained operators agreed on osteoblast counts with a correlation of 0.84 (Bharadwaj et al., 2025). The consequence is visible in published values. Osteoblast numbers compiled from four published series of postmenopausal iliac crest biopsies, in patients of similar age, span 0.59 to 9.3 cells per mm of bone surface (Ledoux et al., 2022). The authors of that review propose that most of the spread reflects the different criteria used to identify osteoblasts rather than differences between patients. Manual counting remains the de facto standard, although it is labor-intensive and highly repetitive (Brent and Emmanuel, 2023), which limits the number of donors and sections a study can include. Automated analysis can address this variability, because a trained tool can apply the same identification criteria to every image. This capability can enable reliable comparison among experimental groups and across multiple studies.

Bone histomorphometry is conventionally performed on undecalcified sections with stains chosen for bone (Bharadwaj et al., 2025; Jørgensen et al., 2026). Much histologic evaluation of bone, however, uses a different preparation: fixation and decalcification followed by paraffin processing, microtome sectioning, and hematoxylin and eosin (H&E) staining (Yoshitake et al., 2022). The same preparation is common in regenerative research. In a systematic review of 77 in vivo studies of osteoinduction by scaffolds, histology was performed predominantly in paraffin after decalcification, and the sections were frequently stained with H&E (Veronesi et al., 2020). In a systematic review of tissue engineering in alveolar bone defects, a majority of studies (66.7%) reported decalcified, paraffin-embedded histology (Shanbhag et al., 2017). Decalcification removes the mineral, so measures that depend on mineralization are not available on such sections. Cell morphology is preserved, however, and paraffin sections are considered better suited than resin sections to the assessment of bone cellularity and cell morphology (Maglio et al., 2019). Because H&E is the most common histological stain (de Haan et al., 2021), such sections are already held in clinical and research archives.

For H&E sections of other tissues, automated identification of cells is already established. Over the past decade, artificial intelligence (AI) has transformed nucleus detection in soft tissues and organs, and deep-learning tools now locate and outline individual nuclei automatically (Hosseini et al., 2024; Song et al., 2023). Deep learning is a family of AI methods that learn patterns directly from example images. One of the most widely used, HoVer-Net, was developed on tumor datasets that contain no bone, so neither it nor comparable tools are optimized for bone applications (Graham et al., 2019). Bone-specific tools exist but stop short of counting bone cells by type. The tool of van Eekelen et al. (2022) performs segmentation, the assignment of each image pixel to one category, such as bone matrix or marrow, but does not identify osteoblasts or osteocytes. Other tools each target a single cell type, most often the osteocyte (Lui et al., 2022; Shinohara et al., 2024; Tabata et al., 2022; Vetter et al., 2026). The closest multi-cell-type tool, ADAM, identifies osteoblasts and osteoclasts on undecalcified sections stained with Masson-Goldner trichrome rather than H&E and does not address osteocytes (Bharadwaj et al., 2025). To our knowledge, no tool identifies both osteoblasts and osteocytes on decalcified H&E sections.

The cues for this identification are present on the H&E section. Osteoblasts line the bone surface, and a subset becomes embedded in the matrix they deposit, persisting there as osteocytes (Florencio-Silva et al., 2015; Henry and Bordoni, 2023; Kazama et al., 2011). On decalcified H&E sections, neither cell carries a distinguishing stain, and their nuclei can overlap in size and appearance. A reader therefore separates them by position: an osteoblast lies on the bone surface, and an osteocyte lies within a lacuna in the bone matrix (Bonewald, 2011; Florencio-Silva et al., 2015). However, osteocytes can lie within 25 µm of the surface (Qiu et al., 2002), so distance alone does not distinguish an osteocyte from an osteoblast close to the surface. Hematoxylin staining intensity, which reflects nuclear chromatin density (Martino et al., 2020), offers a potential second cue. A segmentation of the bone matrix locates the bone surface, from which the distance of each nucleus is measured. Color deconvolution separates an H&E image into its two dyes, hematoxylin, which stains cell nuclei, and eosin, which stains the extracellular matrix, and quantifies the intensity of each dye for every detected nucleus (Hidalgo-Gavira et al., 2020; Pérez-Bueno et al., 2021; Ruifrok and Johnston, 2001), an established measurement (Martino et al., 2020; Yu et al., 2016). Neither measurement requires a stain beyond H&E.

Here, we report OsteoVision, an open-source toolkit that identifies osteoblasts and osteocytes on decalcified H&E-stained sections. OsteoVision is intended for studies that compare osteoblast and osteocyte densities between groups of donors or specimens on decalcified H&E sections. The toolkit was developed and tested on human femoral head bone, and its statistics workflow was applied to expert counts to compare cell densities by donor sex and age. OsteoVision segments the bone matrix, detects nuclei, and classifies each nucleus detected in the bone or in the marrow next to its surface as an osteoblast or an osteocyte from its distance to the bone surface, its morphology, and its staining intensity. Osteoclasts are multinucleated and do not fit an approach that treats each nucleus as one cell, so they are not addressed in the present work (see Methods §2.2). Deep-learning tools are typically released as research implementations that assume computational expertise. By contrast, a researcher runs OsteoVision on a folder of images without writing code. We release the whole-slide images (WSIs) and expert annotations as a reference dataset available under a data use agreement. Tested on each of 15 donors after training on the other 14, the classifier separated osteoblasts from osteocytes among expert-matched detections with a mean per-donor area under the receiver operating characteristic curve of 0.97, and staining features contributed more than distance from the bone surface. In the expert counts, osteoblast density was higher in female than in male donors. Further species- or tissue-specific validation could enable applications to animal models of bone regeneration research. OsteoVision thus offers bone researchers automated identification of osteoblasts and osteocytes across whole decalcified H&E-stained sections, without programming, as an open-source toolkit accompanied by an annotated reference dataset. OsteoVision applies the same identification criteria to every image and is designed to extend comparisons of bone cell densities to more donors and sections than manual counting can cover.

## 2. Materials and methods

### 2.1 Dataset

Human trabecular bone samples were obtained from femoral heads removed as surgical waste during total hip arthroplasty surgeries at Radboud University Medical Center. Donor sex and age for 15 donors (8 female, 7 male; age range 47–72 years) were recorded. The Medical Research Ethics Committee (METC Oost-Nederland) has reviewed the study and concluded that it does not fall within the scope of the Dutch Medical Research Involving Human Subjects Act (WMO), because the study exclusively utilizes fully anonymized human tissue. Formal ethical approval was therefore waived (see Ethics Statement). Upon receipt, femoral heads were stored at 4 °C for up to 72 hours. Multiple osteochondral cylinder cores were extracted from each femoral head using an 8 mm diameter trephine drill (MF Dental) operating at 10,000 rpm under phosphate-buffered saline (PBS) irrigation. Articular cartilage was removed using a circular diamond table saw (Minitom 4431361, Struers) at 400 rpm under PBS irrigation, leaving trabecular bone.

The trabecular bone samples were fixed in 10% buffered formalin for 24 to 48 hours and stored in 70% ethanol. Decalcification was performed by immersion in 10% ethylenediaminetetraacetic acid (EDTA, Sigma-Aldrich; pH 7.2–7.4) for at least 2 weeks, until complete demineralization, confirmed by X-ray radiography showing the absence of residual mineral. The decalcified samples were cleared in xylene on an automated tissue processor (TSP-6A/6B, Infitek), embedded in paraffin (Paraplast, Leica), sectioned at 5–6 µm thickness on a microtome (Microm HM 335E), and stained manually with H&E. Staining used Delafield’s hematoxylin and 0.3% eosin Y in 96% ethanol, followed by dehydration in ethanol, clearing in xylene, and mounting in DPX. The stained sections were digitized as WSIs on 3DHISTECH Pannoramic 1000 whole-slide scanners (two units of the same model; 20× objective; native resolution 0.2426 µm/pixel), producing 310 MIRAX (.mrxs) image files.

Each WSI contained multiple histological sections. Before annotation, one author (G.L.K.) excluded sections showing confounding artifacts on visual inspection, specifically saw-cutting damage and debris that blurred the tissue at the magnification needed for cellular annotation. Every image retained at least one section. When more than one section remained in the image, the sections were consecutively indexed, and one was selected as a reference section using a random number generator.

To establish the ground truth, the expert reference for bone cell location and type, de-identified .mrxs images, whose file names did not show donor sex or age, were provided to iMerit. At iMerit, professional image annotators with expertise in biomedical image analysis annotated the one reference section per slide that had been selected in advance (see above) within the open-source Automated Slide Analysis Platform (ASAP) software (Litjens, 2015). Annotators followed a written protocol with reference images (Supplementary Information, Appendix C). Osteoblasts were defined as nuclei forming a single layer along the bone surface, including flat bone-lining nuclei; osteocytes as nuclei within lacunae in the bone matrix; and osteoclasts as multinucleated cells in depressions of the bone surface. Empty lacunae were not annotated, and blurred areas were skipped. Each annotated section carries a rectangular region of interest (ROI) drawn around that section and expert dot annotations identifying individual osteoblasts and osteocytes. Osteoclasts, because of their multinucleated morphology, were marked with polygon annotations. These annotations were stored as ASAP XML files, a structured text format. Each annotated image was reviewed by a second trained annotator, and a pathologist at iMerit audited a subset of the images (20%). The full dataset, including the WSIs and expert annotations, is available under a data use agreement from the Radboud Data Repository (https://doi.org/10.34973/qr4n-5x28) (Koons, 2026).

### 2.2 Pipeline overview

The OsteoVision toolkit analyzes each image in six steps (Figure 1):

**Figure 1.**
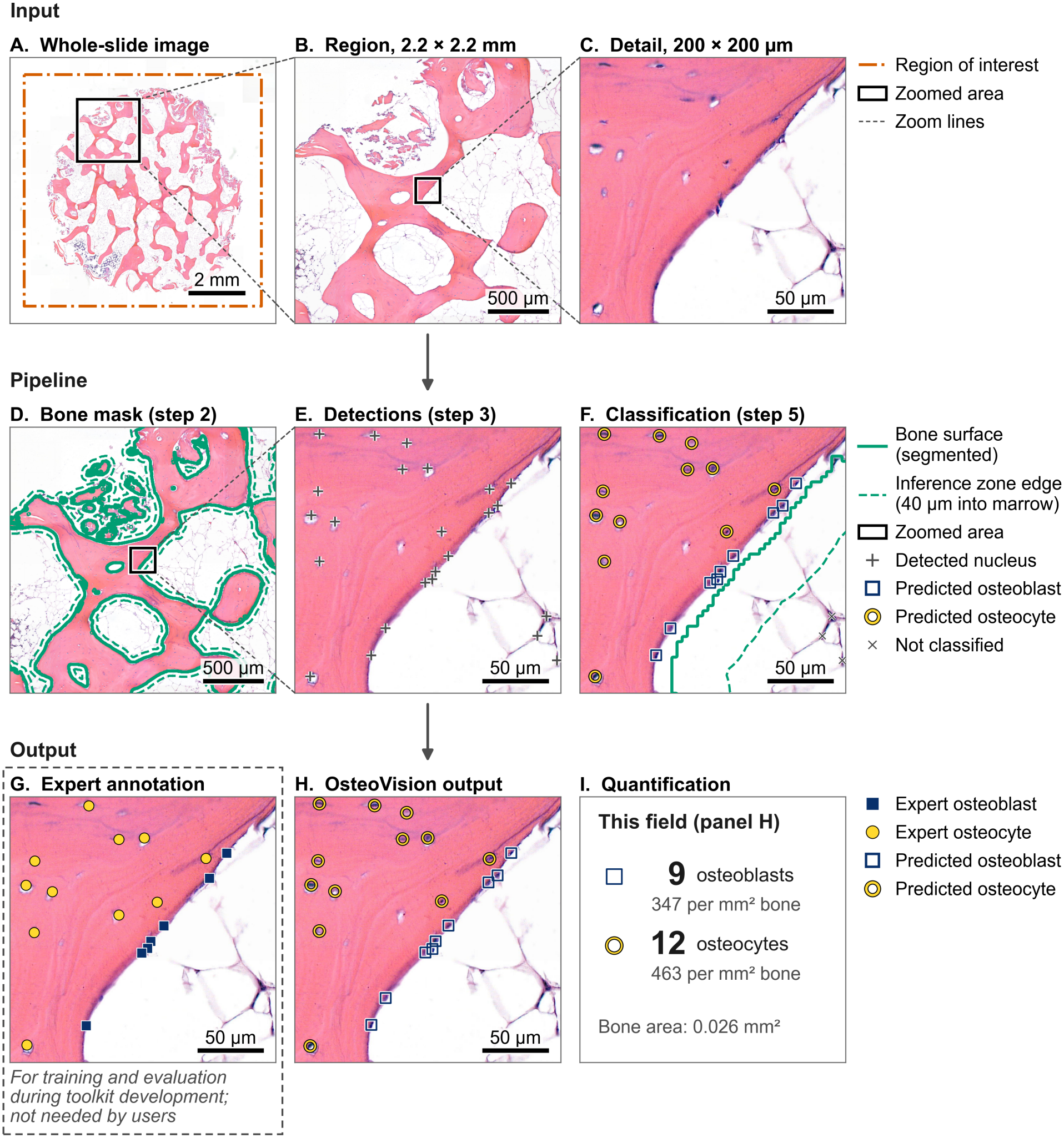
Pipeline overview. OsteoVision applied to one hematoxylin and eosin (H&E)-stained whole-slide image of femoral head trabecular bone (image BONE_0235 of the deposited dataset). Input. (A) The whole-slide image with its region of interest (ROI), the image area in which cells were annotated. (B and C) Enlarged regions of 2.2 × 2.2 mm and 200 × 200 µm, respectively. Pipeline. (D) Bone segmentation (Step 2) by the segmentation tool of van Eekelen et al. (2022), adapted to H&E, with the segmented bone surface and the marrow-side edge of the inference zone, 40 µm from the bone surface. The inference zone is the region in which the trained classifier labels nuclei when it is run on new images. (E) The 24 nuclei detected by HoVer-Net (Step 3) in the field in C. (F) Cell-type classification (Step 5): nuclei classified as osteoblasts and osteocytes. Nuclei outside the inference zone (more than 40 µm from the bone surface on the marrow side) are not classified. Output. (G) Expert annotation of the field, which served to train and evaluate the classifier during toolkit development and is not needed to run OsteoVision. (H) OsteoVision output: the cells classified within the inference zone. (I) The counts that OsteoVision reports for the field in H, with their densities per mm² of bone. Classifier predictions use the default inference settings, including the 5th-percentile hematoxylin filter that removes the weakest-staining osteocyte predictions (Methods §2.2.5). For clarity, the figure shows one field; in practice, OsteoVision reports these values for the whole ROI in A. Steps 1, 4, and 6 produce no image of their own and are not shown here.

Step 1: ROI alignment and coordinate mapping. Converts each ROI outline into a mask aligned with its WSI.

Step 2: Bone segmentation. Segments the bone matrix within the ROI with the segmentation tool of van Eekelen et al. (2022), adapted to H&E.

Step 3: Cell detection. Detects all nuclei in the ROI with HoVer-Net (Graham et al., 2019) and measures each nucleus’s distance from the bone surface.

Step 4: Detection evaluation. Matches HoVer-Net detections to ground-truth dot annotations and computes detection metrics.

Step 5: Cell-type classification. Labels each detected nucleus as an osteoblast or an osteocyte with OsteoVision’s trained classifier, which can also be refitted on new annotations.

Step 6: Cell densities and donor-level models. Converts per-slide counts to cell densities (cells per mm² of bone) and fits the statistical models (Methods §2.3).

All steps are packaged as Docker containers, self-contained software packages that bundle a program with everything it needs to run, to ensure reproducibility and ease of use (Boettiger, 2015; Merkel, 2014). Steps 2 and 3 require an NVIDIA graphics processing unit (GPU), a higher-capacity processor that usually requires access to a computational cluster or a dedicated workstation. All other steps run on a central processing unit (CPU), as found in any standard computer. Users without GPU access can skip Steps 2 and 3 (Methods §2.4).

### Osteoclasts

Osteoclast annotations are present in the dataset as polygon outlines (Methods §2.1), but osteoclasts are not analyzed by the pipeline. They are excluded from detection evaluation (Step 4), classifier training (Step 5), and the statistical analysis (Step 6), for two reasons. First, osteoclasts are multinucleated and were annotated as polygons, so they do not fit a pipeline that treats each detected nucleus as one cell. Second, their annotations are sparse (366 polygons on 51 of 310 slides, from 7 of 15 donors, versus 754,042 dot annotations for osteoblasts and osteocytes; Supplementary Tables S2 and S3), which gives insufficient statistical power for classifier training or donor-level modeling. The per-slide polygon counts and their bone-surface distances are reported in Supplementary Table S3, so that these annotations can be located and reused.

#### 2.2.1 Step 1: ROI alignment and coordinate mapping

The ROI marks the section to be analyzed, such that all later steps operate only inside of it. Each ROI annotation (an ASAP XML rectangle) is converted into a binary, multi-resolution (pyramidal) TIFF mask using the Python library wholeslidedata (van Rijthoven, 2022). In the mask, pixels inside the ROI are set to 1 and pixels outside to 0, at the WSI’s native (full-resolution) base level. A metadata record stores each slide’s base µm/pixel, selected working resolution level, and the scale factors relating levels to the full-resolution image.

#### 2.2.2 Step 2: Bone segmentation

##### Segmentation tool

Bone segmentation is performed by the segmentation tool of van Eekelen et al. (2022), adapted to H&E. The published tool was developed on periodic acid-Schiff (PAS)-stained bone marrow biopsies (van Eekelen et al., 2022). The H&E version used here was retrained using sparse annotations of six cell and tissue types, including bone, in 17 H&E-stained bone marrow biopsy WSIs. These were supplemented by 19 annotated PAS-stained WSIs converted to the appearance of H&E with a cycle-consistent generative adversarial network (cycleGAN). This retraining was done by L. Maas at the Computational Pathology Group and is unpublished. On four fully annotated H&E test slides, the retrained tool classified every annotated bone region correctly. This deep-learning tool is trained to identify bone matrix in histology images and can be run using our OsteoVision-BoneSeg Docker container (docker.io/glkoons/osteovision-boneseg:v4.1.1; PyTorch 1.2.0 (Paszke et al., 2019), CUDA 10.0 (NVIDIA, n.d.)). The segmentation tool processes the image at 0.5 µm/pixel (level 1 of the WSI pyramid) and outputs a multi-resolution (pyramidal) TIFF in which each pixel is assigned one of seven tissue-class labels (0–6; Supplementary Table S1). Label 2 corresponds to the bone matrix and is the only label used to compute bone area and bone-surface distance, validated by visual inspection in ASAP and consistency with the ground-truth cell distances.

##### Bone area quantification

After segmentation, the Step 2 notebook computes the per-slide analyzed bone area (in mm²) outside the container, by reading the bone-segmentation mask at a pixel spacing of 7.76 µm via ASAP (Litjens, 2015), counting the pixels labeled as bone matrix (label 2), and converting to physical area. This area is based on the segmentation output for the bone-matrix compartment within the ROI. The boundary of the bone-matrix compartment is the bone surface used in subsequent steps. Step 4 (Methods §2.2.4) later uses the bone surface to define the bone-proximity zone: the bone and the marrow within the stated distance of the bone surface, on either side. The quality-control check of Step 4 uses the distance to the nearest segmented bone-matrix pixel. Step 6 (Methods §2.2.6) subsequently uses the bone area for density normalization.

##### GPU compatibility

Bone segmentation requires a Turing-architecture or older GPU (compute capability sm_75 or below). The Step 2 notebook and job script read the GPU’s compute capability before they start, and will stop on GPUs newer than Turing, because on those GPUs the tool runs without an error but writes incorrect masks. The stop can be overridden explicitly. Bone masks were verified on Turing GPUs (RTX 2080 Ti), on which all masks in this study were produced: re-running the released container reproduced the deposited masks exactly. Other GPU generations were not validated. To mitigate this constraint for those without access to such GPUs, the pre-computed bone-segmentation masks are deposited with the dataset, so Step 2 can be skipped.

#### 2.2.3 Step 3: Cell detection

Cell detection uses HoVer-Net, a widely used deep-learning tool for detecting and segmenting cell nuclei in histology images (Graham et al., 2019). HoVer-Net is built on a convolutional neural network (see Appendix A of the Supplementary Information for a glossary of computational terms). We run the published HoVer-Net implementation unmodified in our OsteoVision-CellDetect Docker container (docker.io/glkoons/osteovision-celldetect:v1.2; PyTorch 1.13.1 (Paszke et al., 2019), CUDA 11.6). The run settings and the pinned version of the HoVer-Net code are listed in Supplementary Methods S1. HoVer-Net is applied to the WSI (.mrxs) and its ROI mask at the native scan resolution of 0.2426 µm/pixel (level 0 of the WSI pyramid), without resampling. This pixel size corresponds to the 40× resolution of the PanNuke images, conventionally about 0.25 µm/pixel. PanNuke is a public set of annotated nuclei from many cancer types, on which HoVer-Net’s weights (the numerical parameters set during training) were fitted (Gamper et al., 2020). For each detected nucleus, HoVer-Net records the centroid coordinates, contour, bounding box, predicted cell type, and type probability. The complete per-slide output schema is given in Supplementary Methods S1. Detection requires a GPU with compute capability sm_86 (Ampere) or below; Hopper (sm_90) GPUs are incompatible with this PyTorch version. The wall-clock time of each completed detection run, one slide ROI per run, was recorded by GPU model on five models (A100-SXM4, A100-PCIE, RTX 3080 Ti, RTX 2080 Ti, and GTX 1080 Ti). Bone segmentation and the CPU steps were not timed. Thirty-four slides from three donors were re-timed on several of these models as a hardware benchmark.

Each detected nucleus is mapped from WSI pixel space into the bone-mask coordinate system by a scale-and-offset transform derived from the ROI alignment (Step 1). Distances are computed in micrometers at approximately 4.0 µm/pixel (Supplementary Methods S2 and S3). For each nucleus, the distance to the nearest bone-surface pixel (as defined in Step 2) is computed by a Euclidean distance transform (a map of each pixel’s straight-line distance to the nearest target pixel) on the binary bone mask.

#### 2.2.4 Step 4: Detection evaluation

A quality-control filter excludes slides in which fewer than 80% of ground-truth nuclei lie within 100 µm of the nearest segmented bone-matrix pixel, removing slides with poor mask alignment. Detections and ground-truth annotations are then restricted to bone-proximity zones (Methods §2.2.2) of 20 µm (primary) and 40 µm (sensitivity). Within each zone, each ground-truth annotation is paired with its nearest detection within 10 µm, and the pairs are accepted in order of increasing distance, so that each detection is matched at most once (greedy one-to-one nearest-neighbor matching). Detection evaluation runs in the OsteoVision-Analysis Docker container (docker.io/glkoons/osteovision-analysis:v1.5.1).

Detection performance is reported as precision, recall, and F1 for each zone, both per slide and from counts pooled over all slides (micro-averaged). Precision (the positive predictive value) is the fraction of detections that match an expert-marked cell. Recall (the sensitivity) is the fraction of expert-marked cells that are detected. F1 combines precision and recall into a balanced score (harmonic mean) that reflects the lower of these two quantities. All three measures range from 0 to 1. Recall is also reported separately for expert osteoblast dots and for expert osteocyte dots.

#### 2.2.5 Step 5: Cell-type classification

Step 5 labels each nucleus detected in Step 3 as an osteoblast or an osteocyte. This labeling uses a classifier, a statistical method that combines several measurements of each nucleus into the probability that the nucleus is an osteoblast rather than an osteocyte. The measurements follow the cues an expert uses by eye: where the nucleus lies relative to the bone surface, its shape, and how it stains. The classifier was trained on detected nuclei that matched an expert annotation and tested on donors held out of training. Once trained, it is applied to new images without further expert input. Classification runs in the OsteoVision-Analysis Docker container.

##### Features

The classifier uses nine features of each nucleus, in three groups (Supplementary Methods S3 to S5). Location (one feature) is the distance from the nucleus to the bone surface, measured on the Step 2 bone mask. Shape (three features) comprises nucleus area, circularity, and bounding-box aspect ratio, measured on the nucleus outline that HoVer-Net returns. Staining (five features) comprises the hematoxylin and eosin mean and standard deviation, and their ratio, in a 32 × 32 pixel patch (about 15.5 µm per side) centered on the nucleus. The hematoxylin and eosin signals are separated by Ruifrok–Johnston color deconvolution (Ruifrok and Johnston, 2001), using a fixed stain matrix rather than one estimated for each slide.

Most of these features encode cues used in expert identification. Osteoblasts line the bone surface as a single layer of basophilic cells with an eccentric nucleus (low surface distance, strong hematoxylin) (Florencio-Silva et al., 2015; Henry and Bordoni, 2023). Osteocytes, by contrast, lie within lacunae embedded in the mineralized matrix (higher surface distance) (Florencio-Silva et al., 2015; Henry and Bordoni, 2023). The bone-surface distance is unsigned, so it does not distinguish a nucleus in the marrow from one in the matrix at the same distance. The staining features are intended to carry that distinction. Eosin variability in the patch around the nucleus is not a classical descriptor, but it separates the two populations in this cohort and is included for that reason. All nine features are standardized (rescaled so that each has a mean of 0 and a standard deviation of 1 among the training nuclei), which makes features measured in different units comparable. The contribution of each feature is reported in Results §3.5.

##### Distance limits

Three distance-based regions are used in this work. The bone-proximity zone (Step 4, detection evaluation) comprises nuclei within 20 µm (primary) or 40 µm (sensitivity) of the bone surface on either side, in the marrow or in the bone. The training set (Step 5) comprises detected nuclei within 40 µm of the bone surface on either side, in the marrow or in the bone. The inference zone (Step 5, new images) is all segmented bone plus the marrow within 40 µm of the bone surface.

Nuclei more than 40 µm from the bone surface on the marrow side are therefore never classified, which restricts the classifier to surface-associated nuclei. The 40 µm limit is a practical search distance around the bone surface, fixed in advance rather than chosen to maximize classifier performance, and not a biological threshold. Because osteocytes can lie within 25 µm of the surface (Qiu et al., 2002), classification does not rely on distance alone (Supplementary Methods S5). Because the training set stops 40 µm inside the bone, the validation metrics exclude osteocytes deeper than 40 µm in the matrix.

##### Classifier and training

Osteoblasts and osteocytes are distinguished by logistic regression, chosen for interpretability: each standardized coefficient reads directly as the contribution of one biological cue (Supplementary Methods S5). To obtain cell-type labels, each HoVer-Net detection is matched one-to-one to its nearest expert dot annotation within 10 µm and takes the cell type of that annotation. These labels are used for both training and performance evaluation. Detections with no expert annotation within 10 µm are excluded from both. The 10 µm matching radius is an operational setting. The effect of this radius on the four-feature reference classifier (the nine-feature classifier without its five stain-intensity features) was negligible across a 5.0–15.0 µm sweep (Supplementary Results). Slides are split at the donor level with a fixed seed into 10 training donors, 2 validation donors, and 3 test donors (207, 46, and 57 slides, respectively), so that all slides from one donor fall in one partition (Supplementary Figure S1A). The released classifier was fit on the training donors and evaluated on the test donors. Because logistic regression has no tuned hyperparameters (settings fixed before the classifier learns from the training data), the validation partition was not used for fitting or model selection. As a nonlinear benchmark, a random forest classifier (a method that combines many decision trees) was also trained on the nine features plus a tenth, the mean patch intensity (settings in Supplementary Methods S5).

##### Performance evaluation

Performance is evaluated in two ways. First, the released classifier, fit on the 10 training donors, is evaluated on the 3 test donors. Second, generalization across donors is assessed by leave-one-donor-out cross-validation (LOO-CV). LOO-CV trains the classifier on 14 donors and tests it on the remaining donor, once for each of the 15 donors (Supplementary Figure S1B). Each LOO-CV result therefore comes from a donor whose slides were not used to fit that classifier. The two validation donors enter the evaluation only through LOO-CV. The main measure is the area under the receiver operating characteristic (ROC) curve (AUC), the probability that a randomly chosen osteoblast receives a higher predicted osteoblast probability than a randomly chosen osteocyte (0.5 is chance and 1 is perfect). Balanced accuracy (the mean of the fractions of osteoblasts and of osteocytes that are classified correctly) and Cohen’s kappa (κ; agreement beyond that expected by chance), both at a predicted osteoblast probability of 0.5, and the AUC of each held-out donor are also reported. Significance of the LOO-CV result is assessed by a permutation test, in which the cell-type labels are shuffled within each donor and LOO-CV is repeated, 200 times (Figure 3C). The nine-feature set was chosen by comparing candidate feature sets under this same LOO-CV protocol, so the reported cross-validated performance depends on that choice (Supplementary Discussion S-D.2).

##### Applying the classifier to new images (inference)

Inference is the use of the trained classifier to label the nuclei of images it was not trained on, here to produce cell counts. At inference, the toolkit labels the nuclei in the inference zone. This zone drops the training set’s 40 µm limit on the bone side, to recover osteocytes deep within thick trabeculae, and keeps the 40 µm limit on the marrow side. This refinement affects only inference and leaves the reported validation metrics unchanged. The classifier has two classes, so every detection in the inference zone is labeled an osteoblast or an osteocyte. The classifier has no class for rejecting a detection. To suppress empty-lacuna false positives among the deep osteocyte predictions, an adjustable slide-relative hematoxylin percentile filter is applied to osteocyte predictions only: on each slide, osteocyte predictions whose mean hematoxylin intensity in the patch falls below the 5th percentile (the default) of all osteocyte predictions in that slide’s inference zone are removed. As an alternative, a layered visualization keeps the deep-bone predictions visible while flagging the uncertain ones (Appendix B, Section B.4). The trained classifier is released with the code as a plain-text parameter file (Methods §2.4), and its standardization values and coefficients are listed in Supplementary Table S4, with the equations in Supplementary Results S-R.2.

#### 2.2.6 Step 6: Cell densities and donor-level models

##### Cell count and density compilation

Ground-truth dot annotations (osteoblasts and osteocytes) are counted per slide from the ASAP XML files. These counts are combined with bone area (from Step 2) and donor metadata (sex, age, block identifier) to produce a per-slide table of absolute counts and densities (cells/mm²). The compilation of osteoblast and osteocyte counts and densities also runs in the OsteoVision-Analysis Docker container.

### 2.3 Statistical analysis

#### Statistical model

Cell density for osteoblasts and osteocytes is modeled using generalized estimating equations (GEE) with a negative-binomial family. The negative-binomial family accounts for overdispersion, that is, counts that vary more than the Poisson model allows (the Poisson model is the standard model for counts and assumes that the variance equals the mean). The GEE accounts for correlation among slides from the same donor. Each model uses a log link and log(bone area in mm²) as an offset term, which converts raw counts into area-normalized densities within the model. Sex and age enter as fixed effects. Images are clustered by donor, with a nested exchangeable working correlation: images from the same tissue block share one correlation, and images from different blocks of the same donor share a second. Blocks therefore enter only as groups of images within a donor, and their arbitrary numbering plays no role. Standard errors are robust (sandwich) estimates with donors as clusters. The negative-binomial dispersion parameter is fixed at 1 rather than estimated; the robust standard errors do not rely on this value being correct. As a small-sample check, confidence intervals and p values are also computed against a t distribution with 14 degrees of freedom, one fewer than the 15 donor clusters. As a sensitivity check, the osteoblast sex effect is also estimated with an exchangeable working correlation within each donor and without block grouping. Sex rate ratios compare female with male donors (female density divided by male density, adjusted for age; 1 means no difference). Age is modeled as a continuous covariate in years, with rate ratios reported per 10-year increase. Estimates are reported as rate ratios (RR; exponentiated coefficients) with 95% confidence intervals (CI). Uncorrected p values are reported for the four prespecified contrasts (sex and age, each for osteoblast and osteocyte density). Significance is also assessed against a Bonferroni-corrected threshold of α/4 = 0.0125. Models are fit with the statsmodels GEE implementation (Seabold and Perktold, 2010). The nested exchangeable working correlation is implemented in the released code as a custom statsmodels covariance structure, because the built-in nested structure did not converge. Age enters in years, and its rate ratio per 10 years is obtained by exponentiating 10 times the age coefficient. The OsteoVision-Analysis Docker container provides this complete statistical specification as runnable code, including the negative-binomial GEE models and the scripts that fit them. The donor sex and age values these models take as covariates are supplied at run time rather than bundled with the code. Donor ages and the slide-to-donor key are not included in the dataset deposit, to protect donor privacy, so the donor-level models cannot be refit from the deposit alone. They are available on request (see Data Availability Statement).

#### Ground-truth versus classifier comparison

To compare the biological findings obtained from expert annotation with those obtained from the classifier counts, the same negative-binomial GEE is refit on the per-slide classifier counts. Both fits use the specification above (sex and age, with images grouped by tissue block within each donor); each slide comes from one block, so the classifier counts carry the same block grouping as the expert counts. Both fits use the full 310-slide, 15-donor cohort. Classifier counts come from the released classifier, fitted on the 10 training donors and applied to all 310 slides. This comparison shows whether the classifier counts lead to the same conclusions on sex and age as the expert counts.

#### Other statistics

Correlations are reported as Spearman’s ρ or Pearson’s r, as stated with each result, and differences between distributions are summarized by the Kolmogorov–Smirnov distance. Quartiles reported in this work are computed by linear interpolation.

### 2.4 Software and reproducibility

#### Open-source software

The OsteoVision code is open source, released under the MIT License (https://github.com/glkoons/OsteoVision, release v1.0.0; Data Availability Statement). The trained classifier is released with the code as a plain-text parameter file. OsteoVision builds on open-source software: Python, the scientific Python libraries listed below, PyTorch, the HoVer-Net code (Graham et al., 2019), and the ASAP annotation software (Litjens, 2015). Two components are free to use but not open source. The bone-segmentation tool of van Eekelen et al. (2022) is provided ready to run inside the OsteoVision-BoneSeg container, with the permission of the Computational Pathology Group. The GPU steps use NVIDIA’s CUDA libraries. The pretrained weights of the two deep-learning tools carry their own terms (Data Availability Statement).

#### Installation and instructions

All steps run in Docker containers, which bundle the code and programs each step needs, so no local Python installation or environment setup is required. For the steps that run on a CPU, the only software a user installs is Docker (or a cluster’s container runtime). The two GPU steps also need an NVIDIA graphics driver and the NVIDIA Container Toolkit (Appendix B, Section B.3.7). Appendix B of the Supplementary Information provides a user guide in four parts. Section B.1 describes the installation. Section B.2 describes how to reproduce the published results from the released dataset on a CPU. Section B.3 describes, step by step, how to run the toolkit on new images without writing code, and Section B.4 describes how to view the results in ASAP.

#### Reproduction without GPU access

Section B.3.7 in Appendix B of the Supplementary Information lists the hardware requirements. Bone segmentation (Step 2) and cell detection (Step 3) require an NVIDIA GPU, which many standard desktop and laptop computers lack. All other steps run on the CPU of a standard computer. To support reproduction without GPU access, the outputs of Steps 2 and 3 for all 310 slides, the tissue segmentation masks and nuclear-detection predictions, are deposited with the dataset. Users without GPU access can therefore run Step 1 (the region-of-interest mask, which needs only a CPU), skip Steps 2 and 3, and continue at Step 4 with the released classifier. The donor-level analyses (the donor split, leave-one-donor-out cross-validation, and the GEE models) also need the slide-to-donor key and donor ages, which are available on request (Data Availability Statement).

#### Containers and software versions

OsteoVision runs in three Docker containers, available from Docker Hub (https://hub.docker.com/u/glkoons): docker.io/glkoons/osteovision-boneseg:v4.1.1 (bone segmentation), docker.io/glkoons/osteovision-celldetect:v1.2 (cell detection), and docker.io/glkoons/osteovision-analysis:v1.5.1 (ROI alignment, detection evaluation, classification, and statistics). Bone segmentation uses PyTorch 1.2.0 with CUDA 10.0 (Python 3.7); cell detection uses PyTorch 1.13.1 with CUDA 11.6 (cuDNN 8) (NVIDIA, n.d.; Paszke et al., 2019). The analysis container runs on CPU with Python 3.11.3 and uses statsmodels 0.14.6 (Seabold and Perktold, 2010) for the GEE models, scikit-learn 1.7.2 (Pedregosa et al., 2011) for the logistic-regression classifier, and the scientific Python stack (NumPy 1.26.4 (Harris et al., 2020), SciPy 1.16.2 (Virtanen et al., 2020), pandas 2.3.3 (The pandas development team, 2025)) with wholeslidedata 0.0.15 (van Rijthoven, 2022) and ASAP 2.2 (Litjens, 2015) for image and annotation handling. The containers are built to the Open Container Initiative standard (Open Container Initiative, 2025) and were validated on a high-performance cluster using Enroot containers launched through the Slurm Pyxis plugin (NVIDIA, 2025a, 2025b). Re-running the released containers on an RTX 2080 Ti reproduced the deposited bone masks exactly and the nucleus detections to within one nucleus per slide. GPU detection is not bit-for-bit deterministic. The OsteoVision-BoneSeg container builds on a base image that holds the segmentation tool, so it cannot be rebuilt from the repository’s source files alone. The prebuilt container is available from Docker Hub.

#### Fixed settings and random seeds

All random seeds are fixed (42 for donor-level data splitting, 1337 for classifier training). The following parameters are fixed across the pipeline and should not be changed without full re-validation: the bone-matrix label (label 2), the 10 µm ground-truth-to-detection matching radius, the 40 µm distance limit (training set and marrow side of the inference zone), the quality-control threshold (at least 80% of ground-truth nuclei within 100 µm of the nearest segmented bone-matrix pixel), the 110 µm Euclidean distance transform crop margin, the 4.0 µm/pixel distance-transform resolution, and the 0.2426 µm/pixel native-resolution fallback. The default coordinate convention (x, then y) matches the output of the public HoVer-Net implementation (Graham et al., 2019). By default, inference uses the asymmetric inference zone and the 5th-percentile hematoxylin filter (Methods §2.2.5). The matching-radius choice has a negligible effect on the four-feature reference classifier (Results §3.7).

## 3. Results

### 3.1 Cohort and dataset

The analysis cohort (Methods §2.1) comprised 310 H&E slides from 15 adult donors (Table 1). Every slide carried expert dot annotations of osteoblasts and osteocytes, totaling 485,552 osteocyte dots and 268,490 osteoblast dots (754,042 cohort-wide). The full per-donor breakdown is given in Table 1 and Supplementary Table S2.

**Table 1.** Per-donor cohort summary (15 donors, 310 slides). Osteocyte and osteoblast columns are expert ground-truth dot counts, rounded to the nearest 1,000 for each donor, while the cohort totals are exact.

| **Donor** | **Sex** | **Blocks** | **Slides** | **Osteocytes (dots)** | **Osteoblasts (dots)** |
|---|---|---|---|---|---|
| 1 | F | 2 | 6 | 7,000 | 4,000 |
| 2 | F | 3 | 20 | 55,000 | 30,000 |
| 3 | F | 4 | 9 | 15,000 | 8,000 |
| 4 | M | 8 | 25 | 45,000 | 19,000 |
| 5 | M | 6 | 27 | 67,000 | 27,000 |
| 6 | M | 8 | 23 | 26,000 | 10,000 |
| 7 | F | 8 | 24 | 38,000 | 40,000 |
| 8 | F | 8 | 24 | 21,000 | 14,000 |
| 9 | M | 6 | 19 | 50,000 | 17,000 |
| 10 | M | 7 | 24 | 30,000 | 15,000 |
| 11 | F | 8 | 24 | 18,000 | 13,000 |
| 12 | M | 8 | 24 | 17,000 | 12,000 |
| 13 | M | 8 | 22 | 38,000 | 23,000 |
| 14 | F | 7 | 18 | 27,000 | 10,000 |
| 15 | F | 7 | 21 | 29,000 | 26,000 |
| Cohort | 8 F / 7 M | 98 | 310 | 485,552 | 268,490 |

### 3.2 Tissue segmentation (Step 2)

Bone tissue segmentation was applied to all 310 slides. The segmentation tool assigned each pixel one of seven tissue-class labels (0–6; Supplementary Table S1) at a working resolution of 0.5 µm/pixel. Visual inspection confirmed that the bone-matrix class (label 2) aligned with the trabecular structure visible on the H&E section. Ground-truth dot annotations corroborated this interpretation. Expert-annotated cells sat at a median distance of 0 µm from the bone-matrix class, and 97.0% of the expert dots lay inside the bone-matrix category or within 10 µm of it. This placement matches the expected positions of osteoblasts on the bone surface and osteocytes within the matrix. Together, these observations indicate that the outer ring of the bone-matrix class accurately represents the trabecular bone surface. The remaining labels were excluded from the area and distance computations. Nuclei that fall in these classes within 40 µm of the bone surface are still classified. These remaining labels include the ambiguous trabecular-edge class (label 6), which marks boundary pixels at the bone-marrow interface that the segmentation tool could not confidently assign, along with the background, marrow, and other tissue classes (labels 0, 1, 3, 4, 5).

Per-slide bone area (mm²) was computed from each tissue mask by measuring the area of the bone-matrix class and converting to physical units. The full per-slide table was used as the offset in the donor-clustered statistical model (Methods §2.3). Per-slide bone area spans 1.72–26.13 mm² across the 310-slide cohort (median 11.06 mm², interquartile range 8.13–14.27 mm², by linear interpolation). The 310 annotated reference sections together contribute 3,539.9 mm² of analyzed bone area, which is 16.9% of the annotated ROI area.

### 3.3 Cell detection (Step 3)

HoVer-Net using pretrained weights produced a centroid, contour, and per-nucleus features for every detected nucleus (Supplementary Methods S1). On the Figure 1 image (BONE_0235), HoVer-Net returned 17,418 detections within the ROI. Across the 310-slide cohort, HoVer-Net supplied 6.09 million total nuclear detections (per-slide median 12,586, interquartile range 7,631–23,080). Detection wall-clock time per slide ROI, timed over 401 completed runs on five GPU models, had per-device medians of 22 to 63 minutes (Supplementary Figure S2). Detection time rose with ROI area on all five GPU models (Spearman ρ 0.53 to 1.00, all p < 0.001). The median detection time ranged from 0.35 minutes per mm² of ROI on the A100-SXM4 to 1.00 minute per mm² on the GTX 1080 Ti. ROI area per slide had a median of 64.3 mm² (range 32.2 to 147.8 mm²).

### 3.4 Detection-vs-ground-truth validation (Step 4)

Detection performance was evaluated on the full cohort by matching HoVer-Net centroids to expert dot annotations within 10 µm, restricted to a bone-proximity zone (Methods §2.2.4). The 20 µm zone contains 47% of the expert dots and the 40 µm zone 67%; osteocytes deeper in the matrix are outside of both zones. A sensitivity analysis of this matching radius is reported in Results §3.7. All 310 slides passed the quality-control threshold of at least 80% of ground-truth dots within 100 µm of the nearest segmented bone-matrix pixel, so no slides were excluded from the pooled metrics.

Per-zone pooled metrics are reported in Table 2 and Figure 2A, and the per-slide F1 distribution across the 310-slide cohort is shown in Figure 2B. Pooled precision was near 0.11 in both zones because HoVer-Net detects nuclei of all cell types, whereas the ground-truth dot annotations mark only osteocytes and osteoblasts. Detections without a matching expert annotation are therefore counted as false positives. Pooled recall was 0.61–0.65. Recall was found to differ by cell type. In the 20 µm zone, osteoblast recall was 0.58 and osteocyte recall was 0.70, and osteocyte recall was the higher of the two in 13 of 15 donors. A plausible explanation is that osteoblasts lie close together along the bone surface, where one-to-one matching lets each detection match only one expert dot. Per-slide F1 in the 20 µm zone ranged from 0.012 to 0.553 (Figure 2).

**Figure 2.**
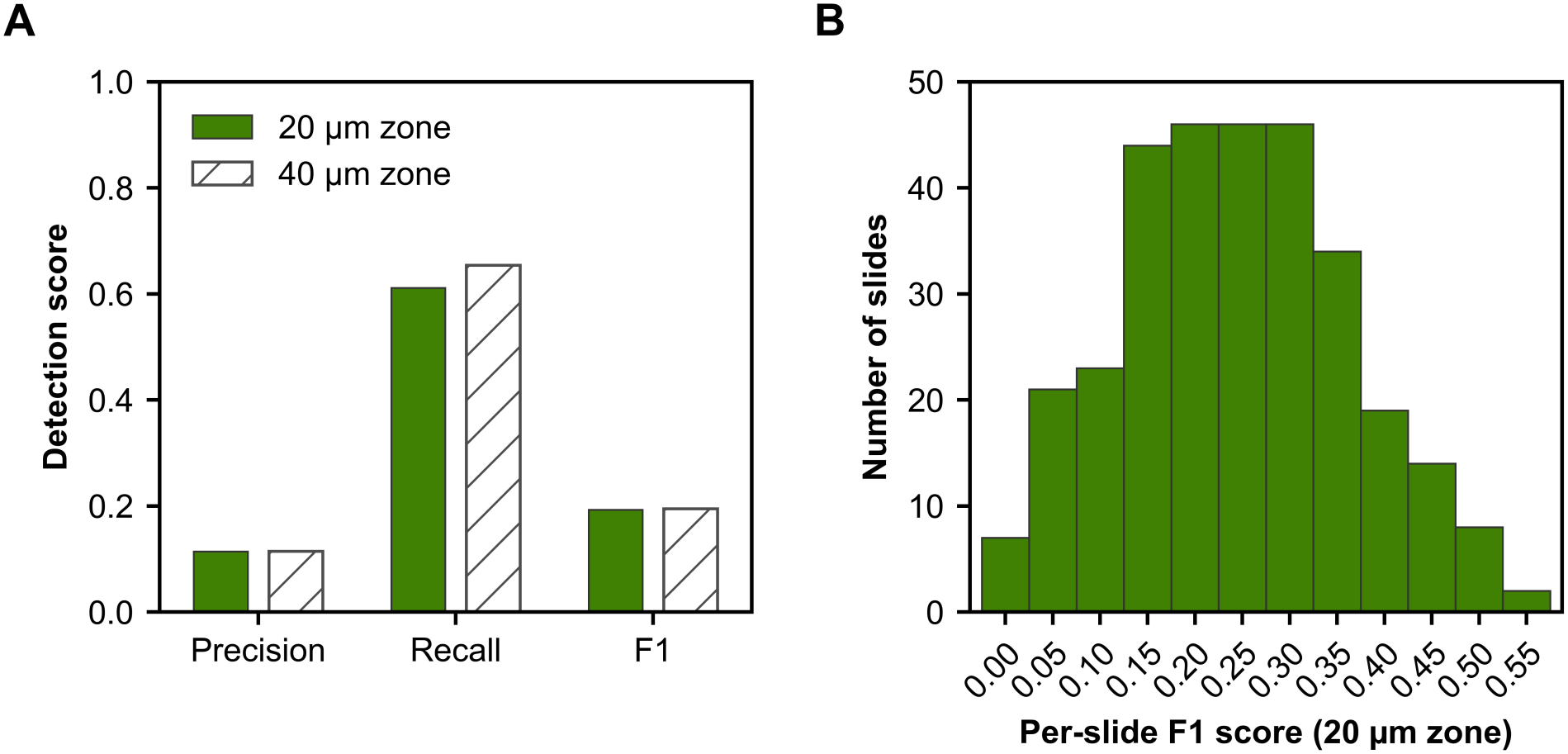
HoVer-Net baseline detection performance. Performance of HoVer-Net, a general-purpose nucleus detector (Graham et al., 2019), before any bone-specific processing, on 310 hematoxylin and eosin (H&E)-stained images from 15 donors. Each detection was matched one-to-one, within 10 µm, to a ground-truth (expert annotation) dot marking an osteoblast or osteocyte. Only nuclei in the 20 µm zone (primary) or the 40 µm zone (sensitivity) were counted. A zone comprises the bone and the marrow within that distance of the bone surface, on either side. (A) Precision, recall, and F1 score micro-averaged over all images, for the 20 µm zone (plain bars) and the 40 µm zone (hatched bars). (B) Distribution of per-slide F1 score in the 20 µm zone. Each image contributes one value (n = 310; median 0.246, range 0.012–0.553). Precision is low by construction (0.11 in both zones), because HoVer-Net detects nuclei of all cell types while the ground truth marks only osteoblasts and osteocytes. Recall is therefore the more informative measure at this step.

**Table 2.** Pooled detection performance of HoVer-Net against expert ground-truth annotations, by bone-proximity zone (310 slides). Median slide F1 is the per-slide median across the cohort.

| **Bone-proximity zone** | **Pooled precision** | **Pooled recall** | **Pooled F1** | **Median slide F1** |
|---|---|---|---|---|
| 20 µm | 0.114 | 0.611 | 0.193 | 0.246 |
| 40 µm | 0.115 | 0.654 | 0.195 | 0.248 |

### 3.5 Classifier training and leave-one-donor-out validation (Step 5)

The nine-feature logistic-regression classifier was trained on about 230,000 ground-truth-matched nuclei. All classification metrics in this section are computed on detections matched to an expert annotation. On a donor-disjoint hold-out of 3 donors (57 slides, about 39,000 nuclei), the classifier reached an AUC of 0.97, balanced accuracy of 92%, and Cohen’s κ of 0.84. Because the feature set was selected under LOO-CV on all 15 donors, these three donors also informed feature selection. The LOO-CV evaluation set comprises 332,389 detected nuclei matched to ground truth, of which 152,246 (46%) are osteoblasts and 180,143 (54%) osteocytes. Osteoblast is the positive class: each nucleus is scored by its predicted probability of being an osteoblast. Under LOO-CV across all 15 donors, the same held-out predictions answer two questions. Pooled across all 15 folds into one curve (the pooled out-of-fold predictions), they show how well the classifier performs overall: the pooled AUC was 0.96 (Figure 3A). Scored one held-out donor at a time, they show how consistent that performance is across donors: the per-fold AUC ranged from 0.94 to 0.98, with a mean of 0.97 ± 0.01 (Figure 3B). The LOO-CV evaluation reuses the full cohort, including the three hold-out donors, so the hold-out and LOO-CV estimates are not independent. A permutation test confirmed significance. In each of 200 permutations, the cell-type labels were shuffled within each donor and LOO-CV was repeated, and no permutation reached the observed mean per-fold AUC (p = 0.005, the smallest p value attainable with 200 permutations; Figure 3C).

**Figure 3.**
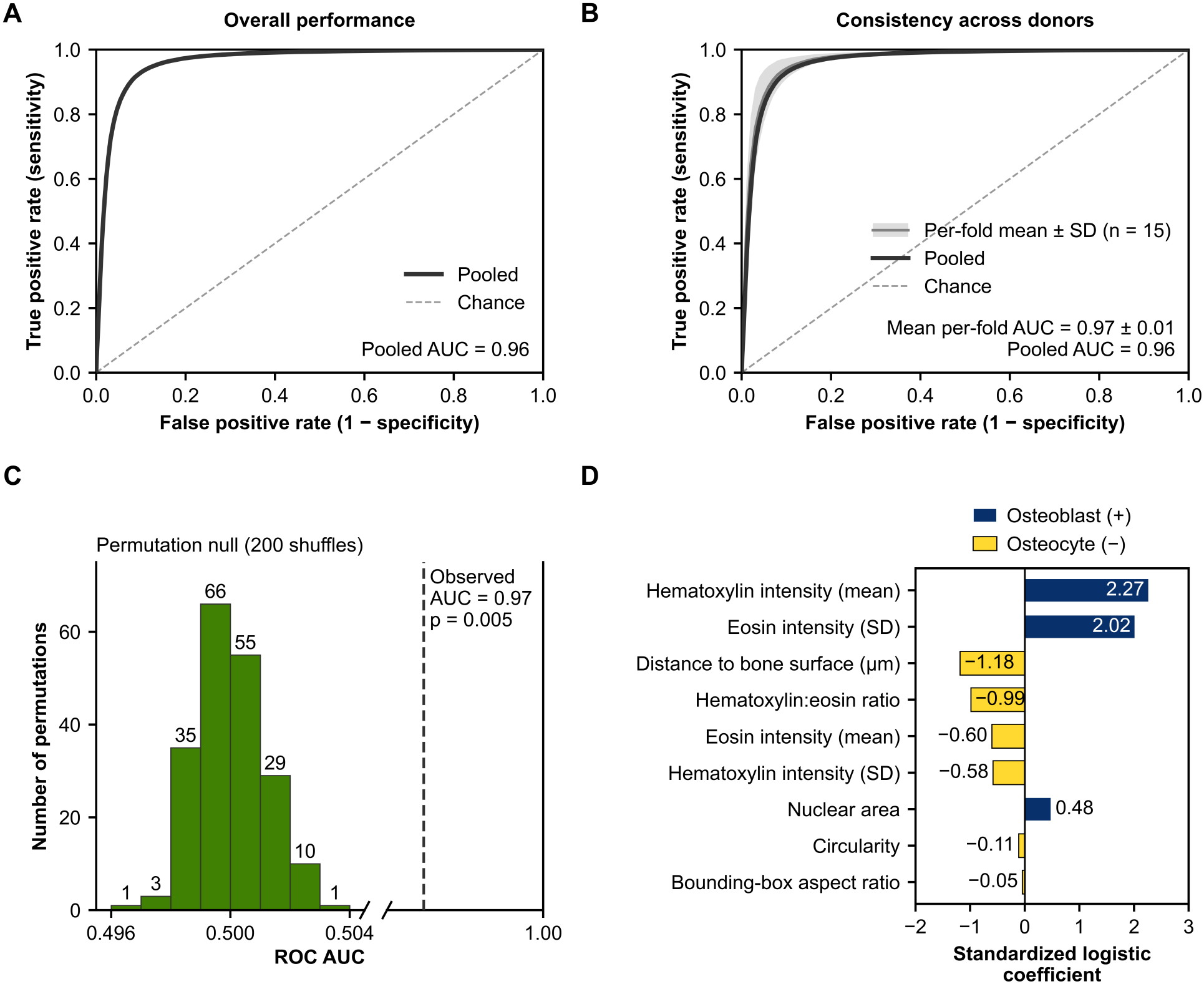
Cell-type classifier performance. Performance of the nine-feature logistic-regression classifier that labels each detected nucleus as an osteoblast or an osteocyte, evaluated on detections matched to an expert annotation. Panels A to C use leave-one-donor-out cross-validation (LOO-CV): each donor’s predictions come from a classifier trained on the other 14 donors. The evaluation set is 332,389 detected nuclei matched to ground truth (expert annotation), of which 152,246 (46%) are osteoblasts and 180,143 (54%) osteocytes. Osteoblast is the positive class: performance is computed on each nucleus’s predicted probability of being an osteoblast. Features are defined in Methods §2.2.5. (A) Overall performance. Receiver operating characteristic (ROC) curve of the pooled out-of-fold predictions of all 15 folds (area under the curve (AUC) 0.96). The gray dashed line marks chance. (B) Consistency across donors. The mean of the 15 per-fold ROC curves, one fold for each held-out donor, with a band of one standard deviation (SD; light gray) and the pooled curve of panel A (dark gray). Per-fold AUC ranges from 0.94 to 0.98 (mean ± SD, 0.97 ± 0.01). (C) Permutation test. Null distribution (green) of the mean per-fold AUC from 200 permutations, with the count of each bin above its bar. In each permutation, the cell-type labels were shuffled within each donor and LOO-CV was repeated. The null lies between 0.497 and 0.503. The dashed line marks the observed mean per-fold AUC of 0.97. No permutation reached it, so p = 0.005, the smallest p value attainable with 200 permutations. The x-axis is broken between the null distribution and the observed value. (D) Standardized coefficients of the released classifier, fitted on the 10 training donors, ordered by absolute size and printed on each bar. Navy bars are positive (a higher feature value favors an osteoblast call), and yellow bars are negative (a higher value favors an osteocyte call). Features were scaled by the mean and SD of the training data, so the coefficients are comparable across units. For example, a one-SD increase in mean hematoxylin intensity (coefficient +2.27) multiplies the odds that a nucleus is an osteoblast by about 9.7, with the other features held constant.

The standardized coefficients placed two stain-intensity features as the dominant osteoblast-positive cues (mean hematoxylin +2.27, eosin standard deviation +2.02), followed by bone-surface distance (−1.18, osteoblasts lying closer to the surface). The two pure-shape features, circularity and bounding-box aspect ratio, contributed negligibly (Figure 3D). All coefficients and standardization values of the released classifier are listed in Supplementary Table S4 (Supplementary Results S-R.2).

A four-feature reference classifier (the same specification without the intensity features) reached a LOO-CV mean AUC of only 0.87 ± 0.07. The intensity features therefore lifted mean LOO-CV AUC by about 0.10 and reduced per-donor variability roughly six-fold (Supplementary Figure S3). The nine-feature set scored higher in every one of the 15 donor folds, by 0.03 to 0.23 AUC (Supplementary Discussion S-D.1). A random forest classifier on the nine features plus the mean patch intensity gave a comparable LOO-CV mean AUC of 0.98 ± 0.01. A classifier using bone-surface distance alone, the fallback for detector output without nucleus outlines (Supplementary Methods S5), crosses a predicted osteoblast probability of 0.5 at about 15 µm from the bone surface: nuclei closer than this distance are classified as osteoblasts, and nuclei farther away are classified as osteocytes.

### 3.6 Cohort-level GEE (Step 6)

#### 3.6.1 Headline epidemiological model (ground-truth counts)

Across the cohort, expert counts gave 75.8 osteoblasts and 137.2 osteocytes per mm² of bone; per donor, the median osteoblast density was 71 per mm² (range 39–149) and the median osteocyte density 142 per mm² (range 60–209). Per-slide expert ground-truth cell counts for osteoblasts and osteocytes were modeled separately against donor sex and age, using a negative-binomial GEE model with images grouped by tissue block within each donor and the log of bone area as the offset (Methods §2.3). The estimated working correlations were 0.55 within and 0.24 between blocks of the same donor for osteoblasts, and 0.51 and 0.37 for osteocytes.

Female donors had approximately 46% more osteoblasts per mm² of bone than male donors (RR = 1.46, 95% CI 1.09–1.97, p = 0.011; Figure 4, Table 3). The osteocyte sex effect was nonsignificant, and neither cell type showed a significant per-10-year age effect on ground-truth counts (Table 3). Uncorrected p values are reported for the four prespecified contrasts. At a Bonferroni-corrected threshold of α/4 = 0.0125, the osteoblast sex effect remains significant (p = 0.0113), and the other three contrasts remain nonsignificant. With a t reference distribution on 14 degrees of freedom, a small-sample check, the osteoblast sex effect yielded p = 0.024 (95% CI 1.06–2.02). Without the block grouping (an exchangeable working correlation within each donor), the osteoblast sex rate ratio was 1.43 (95% CI 1.07–1.90, p = 0.015; small-sample p = 0.029). Under the small-sample variant and without the block grouping, the osteoblast sex effect stays below 0.05 while remaining above α/4.

**Figure 4.**
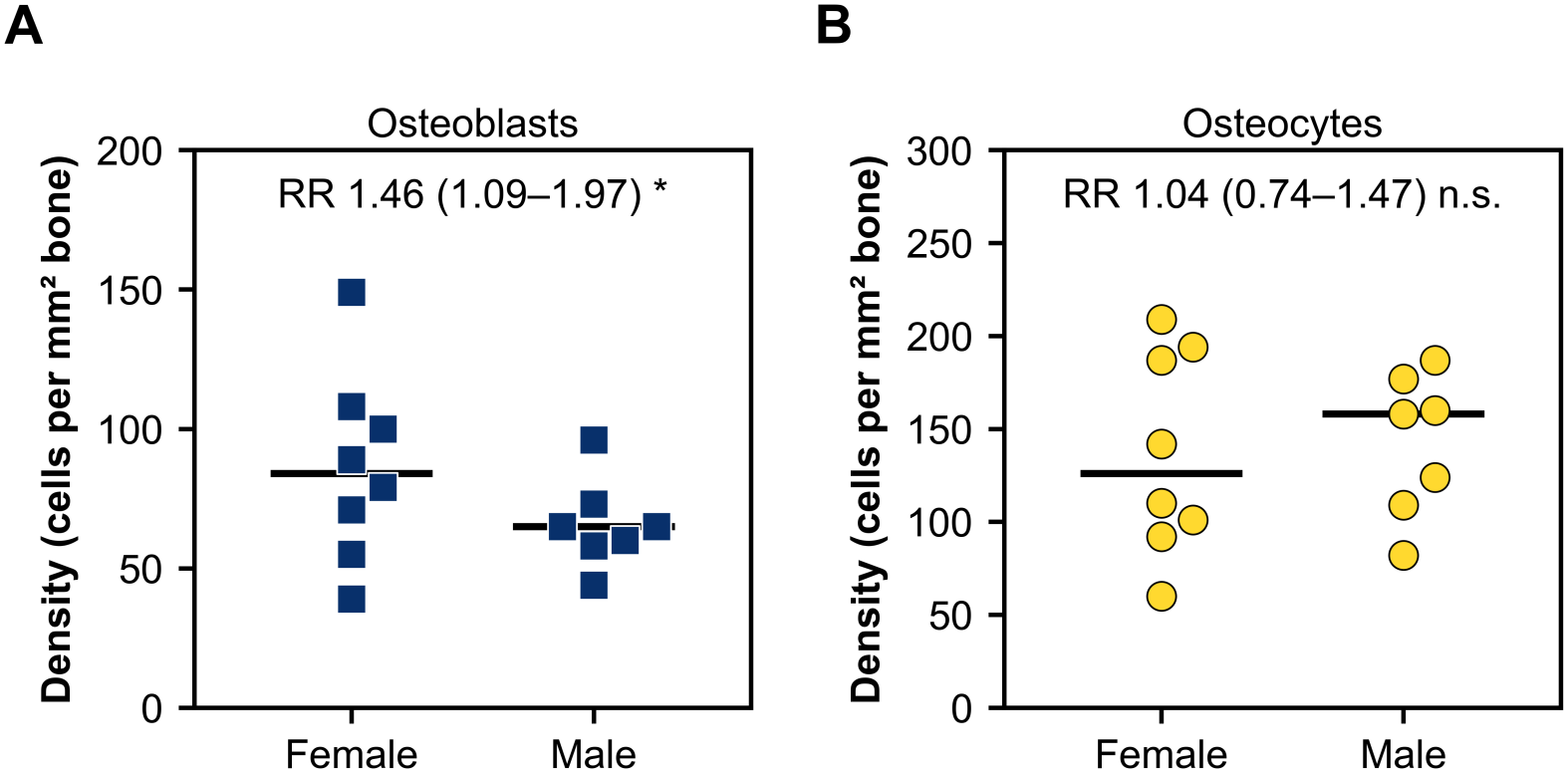
Donor-level cell densities by sex. (A) Osteoblast density. (B) Osteocyte density. Each point is one donor: the donor’s ground-truth (expert annotation) cell count summed over all of their images, divided by their summed segmented bone area (cells per mm² of bone). Each panel shows all 15 donors (8 female and 7 male, aged 47–72 years). Horizontal lines mark group medians, and the y-axes differ between panels. The rate ratio (RR) and 95% confidence interval (CI) in each panel come from a negative-binomial generalized estimating equation (GEE) model of per-image counts with donor clusters, adjusted for sex and age, with images grouped by tissue block within each donor and log bone area as the offset (Table 3). The plotted points are the donors’ observed densities, not adjusted for age, whereas the RR is adjusted for age. For osteocytes, the female median lies below the male median, while the adjusted RR lies above 1 and its interval includes 1. An asterisk marks p < 0.05, and n.s. marks not significant; p values are not corrected for multiple comparisons (Results §3.6.1).

**Table 3.** Headline generalized estimating equation (GEE) rate ratios for ground-truth cell counts. Effect of donor sex (female versus male) and age (per 10 years) on osteoblast and osteocyte density, with images grouped by tissue block within each donor. Rate ratios (RR) are on a multiplicative scale, so the null value is RR = 1; a confidence interval excluding 1 corresponds to p < 0.05.

| **Cell type** | **Effect** | **Rate ratio** | **95% CI** | **Significant** |
|---|---|---|---|---|
| Osteoblasts | Sex (F vs M) | **1.46** | **1.09–1.97** | Yes (p = 0.011) |
| Osteoblasts | Age (per 10 years) | 1.01 | 0.90–1.14 | No |
| Osteocytes | Sex (F vs M) | 1.04 | 0.74–1.47 | No |
| Osteocytes | Age (per 10 years) | 1.05 | 0.88–1.26 | No |

#### 3.6.2 Ground-truth-vs-classifier methodological comparison

A second set of GEE fits is reported as a methodological comparison between the per-slide classifier counts and the expert ground-truth counts. This comparison fits the model of Results §3.6.1 to both count sources, so the ground-truth rows of Table 4 repeat the values of Table 3, and the two sources are compared under a single model specification (the same covariates, working correlation, and offset). The full comparison is reported in Table 4 and visualized in Figure 5. Sex rate ratios compare female with male donors.

**Figure 5.**
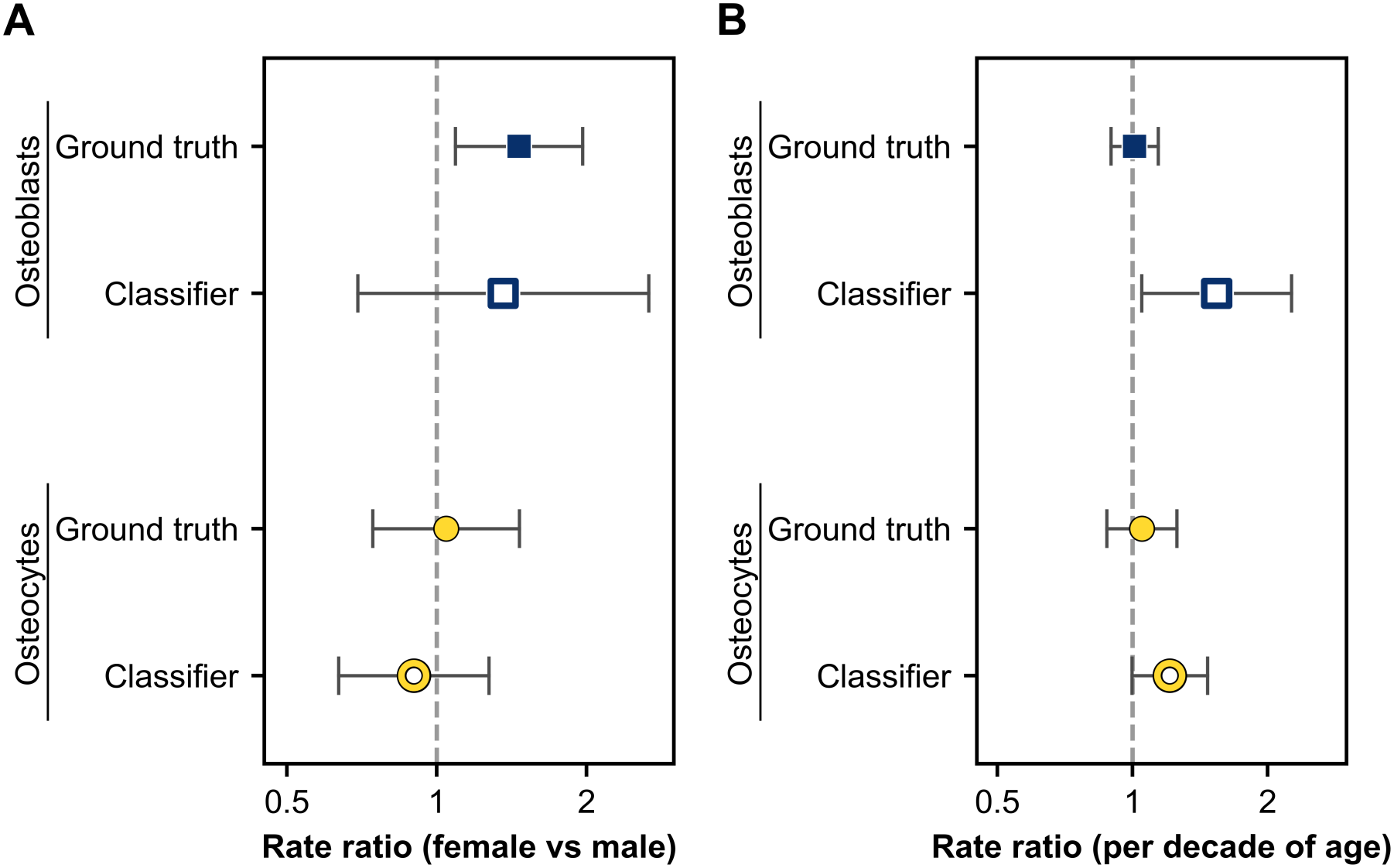
GEE rate-ratio comparison (ground truth versus classifier). Forest plots of rate ratios (RR) estimated twice on the same 310 images from 15 donors: once from ground-truth (expert annotation) counts and once from classifier counts. (A) Sex, female relative to male. (B) Age, per 10 years. Each row is one cell type and one count source. Bars are 95% confidence intervals (CI). The x-axis is logarithmic, and the gray dashed line marks the null value RR = 1; an interval that excludes 1 corresponds to p < 0.05. The comparison of interest is between the two rows of each cell type. Both panels use a negative-binomial generalized estimating equation (GEE) model fitted to per-image counts with donor clusters, with sex and age as covariates, images grouped by tissue block within each donor, and log bone area as the offset, as in Table 3, so both sources are fitted with a single model specification (Table 4). Classifier predictions use the default inference settings, including the 5th-percentile hematoxylin filter that removes the weakest-staining osteocyte predictions (Methods §2.2.5). Classifier counts include every remaining detection in the inference zone, including nuclei that the experts did not mark.

**Table 4.** Methodological comparison of generalized estimating equation (GEE) rate ratios from expert ground-truth counts versus classifier counts, under the model of Table 3 (sex and age, with images grouped by tissue block within each donor). Values are rate ratio (95% confidence interval (CI), p). Bold marks an interval excluding 1 (p < 0.05). Age effects are per 10 years. All four model fits converged.

| **Cell type** | **Effect** | **Ground-truth RR (95% CI, p)** | **Classifier RR (95% CI, p)** |
|---|---|---|---|
| Osteoblasts | Sex (F vs M) | **1.464 (1.090–1.965, p = 0.011)** | 1.360 (0.694–2.667, p = 0.370) |
| Osteoblasts | Age (per 10 years) | 1.011 (0.895–1.141, p = 0.862) | **1.539 (1.049–2.260, p = 0.028)** |
| Osteocytes | Sex (F vs M) | 1.045 (0.744–1.467, p = 0.801) | 0.899 (0.635–1.274, p = 0.551) |
| Osteocytes | Age (per 10 years) | 1.049 (0.876–1.256, p = 0.605) | 1.211 (0.998–1.470, p = 0.053) |

For osteoblasts, the sex rate ratio was 1.46 from ground-truth counts and 1.36 from classifier counts (Table 4, Figure 5). The two count sources disagreed in significance on two contrasts. The osteoblast sex effect reached significance from ground-truth counts (p = 0.011) but not from classifier counts (p = 0.370). The osteoblast age effect reached significance from classifier counts (RR = 1.54 per 10 years, p = 0.028) but not from ground-truth counts (RR = 1.01, p = 0.862). The classifier counts, summed over all slides, were about 4.4-fold denser than the expert dot annotations (about eight-fold for osteoblasts and 2.5-fold for osteocytes), because at inference the classifier assigns every detected nucleus in the inference zone that passes the hematoxylin filter to one of the two classes, including nuclei that the experts did not mark (Methods §2.2.5). Classifier densities are therefore not interchangeable with expert counts. Across the cohort, the hematoxylin filter removed 64,043 osteocyte predictions. Of these, 76.8% matched no expert dot, 23.1% matched an expert osteocyte dot, and 0.1% matched an expert osteoblast dot, so the filter removed about 5% of the detected expert-marked osteocytes.

### 3.7 Sensitivity and robustness

The four-feature reference classifier was robust to the matching radius, and the nine-feature classifier to the distance limit of the training set; the default inference settings (asymmetric inference zone and 5th-percentile hematoxylin filter) changed one classifier-count result (below). Full sweeps are reported in Supplementary Results. With the default inference settings enabled, the classifier’s osteocyte age effect was no longer significant (RR 1.21, p = 0.053), as in the ground-truth counts (RR 1.05, p = 0.605).

## 4. Discussion

### 4.1 Principal findings

OsteoVision automates the classification of osteoblasts and osteocytes in histological bone sections. Working from H&E sections alone, with no special stain and no manual counting, the toolkit segments the bone tissue, detects the nuclei, and labels each one in or next to the bone as an osteoblast or osteocyte. The classification rests on cues an expert uses, made quantitative, together with the staining texture around each nucleus. The two strongest contributors are stain-intensity measures, mean hematoxylin and the variability of eosin staining, followed by the cell’s distance from the bone surface (Results §3.5). Nuclear shape (circularity and aspect ratio) was also included but contributed negligibly. On a 310-slide, 15-donor cohort of femoral head bone, the classifier separated the two cell types among expert-marked nuclei with a mean per-donor AUC of 0.97 when tested on each donor after being trained only on the other 14 (LOO-CV; Figure 3, Results §3.5).

Prior automated tools each cover only part of the task that OsteoVision addresses. ADAM, the closest prior tool for automated bone histomorphometry, segments five tissue components, including osteoblasts, and adds a texture-based classifier of bone turnover (Bharadwaj et al., 2025). However, it operates on trichrome-stained undecalcified sections and does not identify osteocytes. Deep-learning tools have quantified osteocytes and empty lacunae on decalcified femoral head H&E (Lui et al., 2022). None of these tools classifies both osteoblasts and osteocytes from H&E, and none models cohort effects at the donor level. OsteoVision provides both capabilities. The toolkit classifies osteoblasts and osteocytes directly on decalcified H&E, a usual preparation of bone for histologic evaluation (de Haan et al., 2021; Yoshitake et al., 2022). The OsteoVision workflow also relates per-cell counts to donor sex and age. In this study, those counts were the expert annotations. In addition, OsteoVision releases its code as open source, its containers ready to run, and its annotated dataset under a data use agreement.

Beyond classification, the expert counts suggest biological variation of direct interest to the field. In this cohort, osteoblast density was higher in female than male donors (rate ratio 1.46, 95% CI 1.09–1.97), a difference at the cell level, which bone volume indices from micro-computed tomography (microCT) do not measure. If confirmed in larger cohorts, such variation would have implications for tissue engineering and regenerative medicine, in which sex-aware design of biomaterials, cell therapies, and rehabilitation strategies is increasingly recommended (Iijima et al., 2024; James et al., 2021; Koons, 2025; Kurapaty and Hsu, 2022; Mahmoudi et al., 2024). Because OsteoVision runs on H&E images without requiring the writing of code, it can be applied to the histology archives that clinics and laboratories already hold, which could make sex-specific reference values feasible in larger cohorts. To enable such work, we release the whole-slide H&E images and the expert osteoblast and osteocyte annotations as a dataset available under a data use agreement (Data Availability Statement). Taken together, the method and the dataset move cell-level bone histomorphometry beyond the manual-counting bottleneck, from a few sections per donor towards automated, whole-slide quantification across larger cohorts.

We interpret the sex difference in osteoblast density cautiously. No established sex norm exists for osteoblast density, and iliac reference data are mixed. Pooled estimates of osteoid surface, mineral apposition rate, and bone formation rate were lower in females than in males, whereas osteoid volume and osteoid thickness were higher (Ferreira et al., 2025). At least one series found lower osteoid volume and osteoid surface in females (Dos Reis et al., 2007). Meanwhile, higher histologic osteocyte density (Mullender et al., 2005; Torres-Lagares et al., 2010) and higher osteocyte lacunar density (Vashishth et al., 2005) in females have been reported, though the evidence is limited and depends on the skeletal site. Our own findings do not demonstrate a sex-related difference in osteocyte density. There is also a well-documented rise in bone turnover in peri- and postmenopausal females (Schini et al., 2023), a transition which our cohort’s age range (47–72 years) spans. Three caveats apply. First, our femoral head specimens are surgical waste from hip arthroplasty. Primary osteoarthritis is the predominant indication for that surgery, accounting for 87% of primary total hip arthroplasties in the Dutch Arthroplasty Register from 2010 to 2016 (van Steenbergen et al., 2021). The specimens may therefore carry bias from osteoarthritis and from other comorbidities that were not recorded. Second, per-cell density on decalcified H&E is not directly comparable to the surface-referent parameters measured on undecalcified iliac bone. Third, our osteoblast class includes bone-lining cells and is expressed per bone area, so it is not a formation index and depends on the amount of trabecular surface per unit of bone area.

### 4.2 Reliability of detection and classification

The reliability of automated per-cell counts depends on each step of the toolkit, beginning with detection. OsteoVision builds on HoVer-Net, a widely used general-purpose nucleus detector (Graham et al., 2019) that locates every nucleus, not only the two target cell types. The detector’s precision is therefore low by design: every detection without a matching expert annotation counts as a false positive. Recall, the proportion of annotated cells correctly detected, is the relevant measure here, and the detector finds most annotated osteoblasts and osteocytes (recall 0.61; 0.58 for osteoblasts and 0.70 for osteocytes in the 20 µm zone). While this capacity serves as an adequate basis for classification, the missed detections limit absolute counts, and so does the inclusion of nuclei that the experts did not mark, because the classifier assigns every detection in the inference zone to one of the two classes (Results §3.6.2). A future bone-specific detector can reduce both the missed cells and the detections that the experts did not mark.

The classifier that follows detection was built for interpretability: a logistic regression on nine named biological features, whose strongest cues are mean hematoxylin intensity and eosin variability, followed by bone-surface distance (Results §3.5, Figure 3D). The stain features are computed in a patch of about 15.5 µm around each nucleus, so they describe the nucleus together with its immediate surroundings. A random forest on the same features plus the mean patch intensity reaches comparable performance (LOO-CV AUC 0.98 versus 0.97). We therefore retain the linear classifier, whose coefficients can each be read as the contribution of one biological cue.

This accuracy is not uniform across donors. Where osteocytes sit close to the bone surface, bone-surface distance, the primary spatial cue, is less discriminating, but the staining features restore the held-out accuracy to the cohort range (Results §3.5). More generally, the two kinds of cue serve different regions of the bone. Near the surface, distance alone does not cleanly separate the two cell types, and the staining cues are required (an example field with expert annotations is shown in Supplementary Figure S4). Deep in the matrix, location identifies a detection as an osteocyte candidate but cannot exclude an empty lacuna.

The toolkit was also built to be reproducible and accessible to bone researchers. Each step runs in a versioned Docker container that bundles the software the step needs, so a user installs Docker (and, for the two GPU steps, the NVIDIA driver and container toolkit) and follows step-by-step instructions without writing code (Appendix B). HoVer-Net is used exactly as published, and the random seeds and analysis settings are fixed (Methods §2.4). The trained classifier is released as a plain-text file that lists the nine features and their fitted coefficients, so its decision rule can be read and checked directly. In addition, the outputs of the two GPU-dependent steps are deposited with the dataset. A laboratory without GPU access can therefore start from these outputs and run the remaining steps on a standard computer (Appendix B, Section B.2; Methods §2.4; Data Availability Statement).

### 4.3 Empty lacunae: a bone-specific failure mode

Some of the detections OsteoVision labels as osteocytes deep in the matrix can be empty lacunae rather than living cells. Empty lacunae are a normal feature of adult human bone, and their prevalence rises with age (Bonewald, 2011; Dunstan et al., 1990; Qiu et al., 2002). They are therefore an expected source of false positives in any H&E section of this kind. An empty lacuna sits at the same distance from the bone surface as an occupied one, so bone-surface distance cannot separate them, and the classifier might mislabel the empty lacuna as an osteocyte. The two are expected to differ in hematoxylin staining, because a real nucleus takes up hematoxylin and an empty cavity does not.

This difference allows the toolkit to filter some of the cavities without retraining. The hematoxylin filter, enabled by default, removes the osteocyte predictions with the weakest hematoxylin signal and leaves every osteoblast prediction unchanged (Methods §2.2.5). Studies that prefer to keep detected empty lacunae visible can instead use the layered visualization, which flags the uncertain detections rather than removing them. The filter has not been validated against annotated empty lacunae. Empty-lacuna false positives therefore remain an identified source of noise in the osteocyte counts (Supplementary Discussion S-D.3 and S-D.4), and reducing them is a clear target for future work.

For other nuclear-detection pipelines applied to bone, two points follow. First, deep-matrix location alone cannot separate an osteocyte from an empty lacuna. Second, the distinguishing feature, hematoxylin intensity in a patch around the nucleus, is accessible only after color deconvolution (Ruifrok and Johnston, 2001).

### 4.4 Limitations

The principal limitation is cohort size. Fifteen donors allow few clusters for robust standard errors, so the higher osteoblast density in female donors is an association that should be confirmed in a larger cohort. Whether it clears the Bonferroni-corrected threshold depends on the small-sample check and on the block grouping (Results §3.6.1), and the influence of single donors was not assessed. For the classifier, no independent cohort with expert cell-level ground truth was available for external validation (Leavey et al., 2019; Mahbod et al., 2024; Mishra et al., 2018; Norbertczak, 2021; Tratwal et al., 2020; Tratwal and Naveiras, 2021). Generalization was therefore assessed by LOO-CV at the donor level, and the dataset is released to enable external validation of future tools.

The classifier counts are not yet interchangeable with the expert counts. The detector misses some annotated cells, osteoblasts more often than osteocytes (recall 0.58 versus 0.70; Results §3.4), and the classifier labels every detection in the inference zone that passes the hematoxylin filter, including nuclei that the experts did not mark. The classifier counts reproduce the direction but not the significance of the osteoblast sex effect, and they show an age trend that the expert counts do not (Results §3.6.2, Supplementary Discussion S-D.5). The biological findings therefore rest on the expert counts. These reference measurements may have limits of their own. Agreement between annotators was not quantified, and bone segmentation was checked visually and against expert cell positions rather than against manual bone tracings.

Finally, the OsteoVision cell-density measurement is bounded in scope. OsteoVision has only been demonstrated on decalcified H&E sections of femoral head bone from one center, and it reports cell densities per mm² of bone rather than histomorphometric indices. The bone-surface distance is unsigned, so it does not separate the marrow side from the bone side. Bone segmentation also requires Turing-generation or older GPUs (Appendix B, Section B.3.7), but the deposited segmentation masks and detection outputs allow the released cohort to be analyzed without a GPU.

### 4.5 Future directions

OsteoVision already provides two capabilities that, to our knowledge, no other automated tool combines: (i) classification of both osteoblasts and osteocytes on decalcified H&E sections, and (ii) a workflow that relates cell densities to donor sex and age. The nearest-term gains are in the settings that already prepare such sections: research on human bone from orthopedic surgery, surgical pathology, and archives in which H&E is the available stain. In these settings, the toolkit can be applied to existing sections, with no additional staining, to extend cell-level measurement to larger cohorts. No manual counting time was recorded in this study. As a proxy for the manual workload, the expert reference averaged about 2,400 marked cells per section (754,042 annotations on 310 sections). Detection of one section’s ROI took a median of 22 to 63 minutes, depending on the GPU model (Results §3.3). Analysis of undecalcified sections with other stains chosen for bone (Bharadwaj et al., 2025; Jørgensen et al., 2026) will require new training material and a new validation.

A further setting is preclinical research on bone regeneration and biomaterials, in other species and tissues. Preclinical studies commonly report tissue-level outcomes such as bone volume and mineral density, as microCT guidelines specify (Bouxsein et al., 2010). Histology in such studies often measures only the amount of new bone (Han et al., 2018). The cellular response is then inferred rather than measured. In studies that prepare decalcified H&E sections, one automated measurement applied to every section allows standardized cell-level comparison across experimental groups and across laboratories. This use would first require validation in the species and tissue concerned, because the classifier has been validated only on human femoral head bone. Because each feature is a named, measurable quantity, the classifier can be refitted to a new tissue context rather than retrained as a black box. A new species or tissue would need expert annotations for this refit, which the toolkit supports (Methods §2.2). The bone segmentation should also be checked on the new material, with the visual and cell-position checks used here (Methods §2.2.2).

The classifier is validated on donors who underwent total hip arthroplasty. The most consequential next step towards a clinically deployable measurement is validation in disease cohorts such as osteoporosis and bone metastases, in which osteoblast and osteocyte densities are expected to differ (Clézardin et al., 2021; Mullender et al., 2005).

Two clinical routes would feasibly follow. First, a cell-level density, measured as cells per mm² of bone on decalcified H&E, could accompany sections that diagnostic laboratories are already preparing. Second, for patients in whom an H&E bone biopsy is already obtained, that density would complement standard clinical imaging, since densitometry and computed tomography report bone mass and structure yet cannot assess the cells that modify and maintain the tissue. The cellular indices of the American Society for Bone and Mineral Research nomenclature are conventionally measured on undecalcified sections (Bharadwaj et al., 2025; Jørgensen et al., 2026). Neither route displaces those measures, and both would first require external validation on multicenter diagnostic material and evidence of stability across scanners and staining protocols.

Three developments of the method itself would extend these uses. First, targeted changes would address limitations named above. A bone-specific detector would reduce both the missed cells and the detections that the experts did not mark. A signed bone-surface distance, which separates the marrow side from the bone side, is a natural next feature for the classifier. Retraining the segmentation tool in a more current software environment would remove its GPU constraint.

Second, the empty-lacuna problem could alternatively be handled by a three-class classifier labeling each detection as an osteoblast, an osteocyte, or an empty lacuna, modeling the lacuna explicitly rather than filtering it downstream. Empty lacunae have already been detected automatically in osteonecrotic bone (Lui et al., 2022; Shinohara et al., 2024). The main cost is annotation, which could be reduced by having the toolkit pre-generate candidates for expert review rather than labeling from scratch. The same three-class output would also report lacunar occupancy directly rather than as a by-product of filtering.

Third, several extensions follow from the per-nucleus output. Each detected nucleus already carries its bone-surface distance and coordinates. Once detection is restricted to the two target cell types, the same data would support measurements between cells, such as the distance from each osteocyte to the nearest osteoblast. Such measurements capture dynamics that single-cell counts cannot. The coordinates would also support spatial density maps and a test of whether such patterns vary with donor sex and age.

## 5. Conclusions

OsteoVision demonstrates that osteoblasts and osteocytes can be classified automatically on histological bone sections stained with H&E alone, without special stains. The toolkit offers two advantages. First, bone researchers can run it without writing code. Second, it analyzes whole sections, so cell-level measurement can extend to larger cohorts than manual counting allows. As a first application, the OsteoVision statistics workflow was applied to expert counts from 15 donors and showed a higher osteoblast density in female donors. This finding adds preliminary quantitative evidence on sex differences in osteoblast density, for which no established norm yet exists. OsteoVision is intended for such group comparisons of bone cell densities on decalcified H&E sections, in studies of sex and age, of skeletal disease, and of bone regeneration. The toolkit has been tested here on human femoral head bone only, and each new tissue or species would require validation before use. By releasing the whole-slide images and expert annotations as a curated, access-controlled dataset, we provide a shared reference against which OsteoVision and future tools can be compared.

## Author Contributions (CRediT)

Author contributions are reported using the Contributor Roles Taxonomy (CRediT). Gerry L. Koons: Conceptualization, Data curation, Formal analysis, Funding acquisition, Investigation, Methodology, Project administration, Software, Validation, Visualization, Writing – original draft, Writing – review and editing. Leander van Eekelen: Methodology, Software, Writing – review and editing. Salma Dammak: Resources, Writing – review and editing. Thijs Maljaars: Investigation, Writing – review and editing. Peng Wang: Investigation, Writing – review and editing. Mani Diba: Software, Visualization, Writing – review and editing. Sander C. G. Leeuwenburgh: Conceptualization, Resources, Supervision, Writing – review and editing. Jeroen J. J. P. van den Beucken: Conceptualization, Resources, Supervision, Writing – review and editing. Geert Litjens: Methodology, Resources, Supervision, Writing – review and editing.

## Data Availability Statement

### Images and annotations

The WSI dataset (310 H&E-stained slides of trabecular bone from 15 adult donors with osteocyte and osteoblast dot annotations and a subset with osteoclast polygon annotations) is available under a data use agreement (restricted-access Data Sharing Collection) from the Radboud Data Repository at https://doi.org/10.34973/qr4n-5x28 (Koons, 2026). The DOI will become active upon publication of the peer-reviewed article; until then, access can be requested from the corresponding author under a data use agreement. A README file in the collection describes the folder layout, the annotations, and the de-identification of the image files.

### Deposited outputs for reproduction without a GPU

Pre-computed outputs from the two GPU-dependent steps are deposited in the same collection: tissue segmentation masks (multi-class pyramidal TIFF format with label values 0 to 6, Supplementary Table S1; 310 slides) and nuclear-detection predictions (HoVer-Net JSON format, 310 slides), together with per-slide bone-area measurements and the trained classifier file. With these outputs, users without GPU access can run Step 1 (the region-of-interest mask, which needs only a CPU), skip Steps 2 and 3, and continue from Step 4 (detection evaluation) with the released classifier. The collection also holds the source data of the figures (14 CSV files), which do not label donors.

### Donor-level data

Per-donor sex is reported in Table 1. Per-donor age is not released, to protect donor privacy in this small, single-center study. Per-donor age and the key that links each slide to its donor and tissue block are not publicly deposited. They can be made available from the corresponding author upon reasonable request and under a data use agreement, for reproducing the donor-level models, which adjust for sex and age.

### Code, containers, and third-party components

The OsteoVision source code and the Jupyter notebooks that run each pipeline step are openly available at https://github.com/glkoons/OsteoVision (release v1.0.0) under the MIT License. OsteoVision’s trained cell-type classifier is released with the code as a plain-text parameter file, and its values and equations are given in Supplementary Results S-R.2 and Supplementary Table S4. The three containers are available from Docker Hub (https://hub.docker.com/u/glkoons) as docker.io/glkoons/osteovision-boneseg:v4.1.1 (OsteoVision-BoneSeg), docker.io/glkoons/osteovision-celldetect:v1.2 (OsteoVision-CellDetect), and docker.io/glkoons/osteovision-analysis:v1.5.1 (OsteoVision-Analysis). Two third-party components are distributed inside the containers under their own terms. The segmentation tool of van Eekelen et al. (2022) and its weights are inside OsteoVision-BoneSeg, with the permission of the Computational Pathology Group. This tool is not open source and has no separate download; that is, neither its code nor its trained model file can be obtained on its own outside the container. The HoVer-Net checkpoint trained on PanNuke (Gamper et al., 2020) is inside OsteoVision-CellDetect, under the Creative Commons Attribution-NonCommercial-ShareAlike 4.0 (CC BY-NC-SA 4.0) license stated in the HoVer-Net code repository. The PanNuke checkpoint can also be downloaded from the HoVer-Net repository. The code repository lists the SHA-256 checksum of each weight file, a fingerprint against which a downloaded copy can be verified.

[dataset] G. L. Koons, OsteoVision: whole-slide images of H&E-stained human trabecular bone from femoral heads with osteocyte, osteoblast, and osteoclast annotations, Radboud Data Repository (2026), https://doi.org/10.34973/qr4n-5x28.

## Ethics Statement

The Medical Research Ethics Committee (METC Oost-Nederland) has reviewed the study and concluded that it does not fall within the scope of the Dutch Medical Research Involving Human Subjects Act (WMO). Therefore, formal ethical approval was waived. This exemption is based on the fact that the study exclusively utilizes fully anonymized human tissue, which was obtained in a manner that prevents any retrospective identification of the donors. For the same reason, individual written informed consent was not required.

The tissue was femoral head bone removed during elective total hip arthroplasty at Radboud University Medical Center, which would otherwise have been discarded as surgical waste. No tissue was collected specifically for this research, and no tissue was banked or retained beyond the sectioning and digitization workflow.

The researchers had access only to non-identifying donor characteristics: sex and age (in years) at the time of procurement. No link to patient identity or records is held. A slide-to-donor key is retained under restricted access, and it links slides to donor numbers only. During the research, sex and age were embedded in the slide-level identifiers. Both were stripped from the release identifiers (BONE_0001 through BONE_0310), which carry no donor number. Because the slide-to-donor key is retained, the released dataset is classed as pseudonymized, although the key links slides to donor numbers only and no person can be identified. Before release, the handwritten slide label was redacted from every image file (overwritten with a blank image), and the scan date and the scanner’s slide identifier were replaced.

All procedures involving the human bone tissue were performed in compliance with relevant Dutch and European Union laws and institutional guidelines, in accordance with the Declaration of Helsinki and the International Committee of Medical Journal Editors (ICMJE) recommendations. Use of the tissue was carried out in line with the World Health Organization Guiding Principles on Human Cell, Tissue and Organ Transplantation. The authors explicitly declare that the specimens were not sourced from executed prisoners or prisoners of conscience.

Sex and gender reporting follows the Sex and Gender Equity in Research (SAGER) guidelines (Heidari et al., 2024; Koons, 2025). Sex denotes biological sex as recorded at procurement, and gender was not assessed. The cohort comprises 15 adult donors (8 female, 7 male) aged 47–72 years. Analyses of sex differences are reported throughout (see Methods §2.3 and Results §3.6.1).

## Acknowledgments

The authors thank iMerit and Sailakshmi Nammi for expert annotation services, including the osteocyte and osteoblast dot annotations and osteoclast polygon annotations that anchor the validation cohort; Lars Maas for adapting the bone-segmentation tool of van Eekelen et al. from periodic acid-Schiff to H&E staining; Pierpaolo Vendiletti, Joey Spronck, and John-Melle Bokhorst for the HoVer-Net implementation; Konnie Hebeda and Uta Flucke for expert pathologist consultation; and René van Rheden and Natasja van Dijk for histological processing guidance. We also thank the Diagnostic Image Analysis Group at Radboud University Medical Center for providing access to the computational resources that made the analysis reproducible at full-cohort scale, and the histopathology service at Radboudumc for preparing and digitizing the H&E sections analyzed in this work.

## Declaration of generative AI and AI-assisted technologies in the manuscript preparation process

During the preparation of this work, the authors used Anthropic’s Claude and OpenAI’s ChatGPT in order to assist with developing the OsteoVision software, including its source code, and with drafting and editing the manuscript. The authors also used Elicit in order to assist with literature search and reference identification. After using these tools and services, the authors reviewed and edited the content as needed and take full responsibility for the content of the published article.

All figures and images present data from the study. Python scripts rendered Figure 1 and Supplementary Figure S4 from the study’s WSIs and analysis outputs. Python code also rendered the data panels of Figures 2 to 5 and Supplementary Figures S2, S3, and S5 from the study’s result tables, and the workflow diagram of Supplementary Figure S1 from the counts and performance values in the study’s analysis outputs. A Python script also assembled Figure C.1 of the Supplementary Information from the reference images of the annotation protocol, which originated from the study’s own slides. The authors used Claude Code (Anthropic) to assist with writing these scripts, which are released in the code repository. The corresponding author set the design of each data panel, and these design choices were then transferred to the code. A checking script, also written with Claude Code and released with the code, compared every data panel with its source data table: drawn values, labels, colors, text size, and the absence of identifiers. The histology fields shown in Figure 1 and Supplementary Figure S4 were shortlisted by scripted searches run with Claude Code. The corresponding author then chose each final field and reviewed each final figure. No generative AI image tool was used to create or alter any image. The histology panels are crops of the original whole-slide scans, resized only, with no brightness, contrast, or color adjustment. No data were generated, fabricated, or otherwise altered by AI, and every value shown derives from the actual analysis of the histological data.

No AI tool is listed as an author.

