## Supplementary Information for "OsteoVision: an open-source AI toolkit for automated bone cell identification in human histology images"

#### Supplementary Methods S1. HoVer-Net run settings and per-slide output schema

Each slide's HoVer-Net [1] nuclear-detection output is a JSON file. For each detected nucleus, it stores the centroid coordinates (in whole-slide image [WSI] level-0 pixel space), the contour polygon, the bounding box, the PanNuke [2] cell-type label, and the type probability. The full schema is:

```
{
  "mag": 20,
  "nuc": {
    "<id>": {
      "bbox":     [[y0, x0], [y1, x1]],
      "centroid": [x, y],           # WSI level-0 pixels, [col, row]
      "contour":  [[x, y], ...],    # closed polygon, WSI level-0 pixels
      "type":     <int, PanNuke class>,
      "type_prob": <float, 0-1>
    },
    ...
  }
}
```

The `"mag"` field records the magnification setting passed to HoVer-Net (`proc_mag = 20`, the scanner’s 20× objective). On these scans, this setting corresponds to the native resolution of 0.2426 µm/pixel, which matches the approximately 0.25 µm/pixel of the PanNuke images.

**HoVer-Net run settings.** Detection used the published HoVer-Net code (commit 67e2ce5e3f1a64a2ece77ad1c24233653a9e0901 of the original repository, https://github.com/vqdang/hover_net), unmodified, with the PanNuke checkpoint `hovernet_fast_pannuke_type_tf2pytorch.tar`. It was run in whole-slide mode with `model_mode = fast`, `nr_types = 6` (five PanNuke nucleus types plus background), `batch_size = 32`, `nr_inference_workers = 2`, `nr_post_proc_workers = 2`, `proc_mag = 20`, `chunk_shape = 5000`, and `tile_shape = 2048`, with the region-of-interest (ROI) mask as the input mask. The exact command is in `examples/slurm/step3_hovernet.sh` of the code repository.

#### Supplementary Methods S2. Detection-to-bone-mask coordinate transform

HoVer-Net centroids (in WSI pixel space) are mapped into the bone-mask coordinate system by a scale-and-offset (affine) transform derived from the ROI alignment. With mask-space origin (`x0_mask`, `y0_mask`), whole-slide-image origin (`x0_wsi`, `y0_wsi`), and per-axis scale factors:

```
x_mask = x0_mask + (x_wsi - x0_wsi) * scale_x
y_mask = y0_mask + (y_wsi - y0_wsi) * scale_y
```

Physical distances in micrometers are obtained by multiplying pixel distances by the distance-transform resolution, a target of approximately 4.0 µm/pixel obtained by selecting the nearest available pyramid level.

#### Supplementary Methods S3. Bone-surface distance and the Euclidean distance transform

The bone mask produced in Step 2 is generated at 0.5 µm/pixel. For each detected nucleus, the distance to the nearest bone surface is read from an unsigned Euclidean distance transform of the bone mask, computed with `scipy.ndimage.distance_transform_edt`. The bone surface is defined as the boundary of the bone-core region (label 2 of the segmentation tool of van Eekelen et al. [3], adapted to hematoxylin and eosin (H&E) staining) after a one-pixel erosion. The transform is evaluated at a target resolution of approximately 4.0 µm/pixel, obtained by selecting the available pyramid level nearest to 4.0 µm/pixel rather than a fixed downsampling. Every bone-surface distance reported in this work uses this calibration, including the 40 µm distance limit of the training set, the single-feature decision boundary of about 15 µm, and the 14.0 µm cohort-median osteoclast distance.

#### Supplementary Methods S4. Stain deconvolution and optical-density features

H&E images are separated into hematoxylin, eosin, and residual channels by color deconvolution using the fixed Ruifrok and Johnston stain matrix [4]. The deconvolution is implemented directly as a fixed $3 \times 3$ transform rather than through a general image-processing library. Red-green-blue values are first converted to optical density (OD) before the inverse stain matrix is applied. OD is computed per channel as $OD = -\log10(\max(I/255, 1/255))$, where $I$ is the 8-bit intensity. The stain matrix has rows (red, green, and blue OD) of (0.65, 0.70, 0.29) for hematoxylin, (0.07, 0.99, 0.11) for eosin, and (0.27, 0.57, 0.78) for the residual channel. The stain values are obtained by multiplying each OD vector by the inverse of this matrix. A fixed matrix is used rather than a matrix estimated from each slide (the Macenko method [5]) because estimating the matrix from a single small patch per nucleus is unstable, while slide-to-slide drift is limited in this single-center cohort. Deconvolution is applied per nucleus, on a $32 \times 32$ px patch at pyramid level 1 (approximately 240 $µm^2$, about 15.5 µm on a side) centered on the nucleus. The five OD features (hematoxylin mean, hematoxylin standard deviation, eosin mean, eosin standard deviation, and the hematoxylin-to-eosin ratio) are computed within this patch.

#### Supplementary Methods S5. Cell-type classifier: features, training, and validation

Each detected nucleus is classified as an osteoblast or an osteocyte by a logistic-regression classifier over nine features: bone-surface distance (Supplementary Methods S3), nuclear area, circularity, and bounding-box aspect ratio, together with the five OD features (Supplementary Methods S4). The bounding-box aspect ratio is the shorter side of the axis-aligned bounding box of the nucleus contour divided by the longer side. In the parameter file, this feature is named `bbox_eccentricity`. The five stain features are means and standard deviations from the fixed-matrix Ruifrok–Johnston color deconvolution of OD in the OsteoVision implementation, so they can be negative. Features from another deconvolution tool must be recomputed with the OsteoVision code before the released parameters are applied. The classifier is a scikit-learn `LogisticRegression` with L2 regularization (`penalty = l2`, inverse regularization strength `C =`

`1.0`), the lbfgs solver (`max_iter = 1000`), and balanced class weights (`class_weight = balanced`). Features are standardized with a `StandardScaler` fit on the training data, and the random seed is 1337 (`random_state = 1337`). Predicted classes, used for balanced accuracy and Cohen’s κ, are assigned at a predicted osteoblast probability of 0.5. The standardization values and coefficients of the released classifier are listed in Supplementary Table S4, and its equations are given in Supplementary Results S-R.2. The random forest benchmark is a scikit-learn `RandomForestClassifier` with 200 trees, a maximum depth of 12, balanced class weights, and random seed 1337.

Donors are split at the donor level (seed 42) into 10 training, 2 validation, and 3 test donors (207, 46, and 57 slides); the validation split is unused. This development split is distinct from the leave-one-donor-out cross-validation (LOO-CV) used to report performance in the main text, which cycles the held-out donor across the full cohort. Training used about 230,000 nuclei, and the imbalance between osteoblasts and osteocytes is handled by the balanced class weights.

For the flat-format HoVer-Net output path, in which contour polygons and per-nucleus pixels are unavailable, a single-feature fallback classifies on bone-surface distance alone. Its decision boundary of about 15 µm is the bone-surface distance at which the distance-only classifier crosses a predicted osteoblast probability of 0.5, and this boundary is interpretable as a distance from the bone surface.

**Rationale of the 40 µm limit:** The 40 µm distance limit of the training set, also the marrow-side limit of the inference zone, is a practical search distance around the bone surface, fixed in advance rather than chosen to maximize the area under the receiver operating characteristic curve (AUC). Cell-type labels derive from expert annotations rather than from distance, so the distance limit determines only which detected nuclei enter the training set, not how they are labeled. Osteocyte lacunae can occur within 25 µm of the trabecular surface [6], so bone-surface distance alone cannot separate osteoblasts from osteocytes near the surface. The classifier therefore combines distance with the stain-space and morphology features. A sweep of the distance limit from 0 to 40 µm confirmed that the nine-feature classifier is robust to this choice (Supplementary Results).

### Supplementary Results

#### S-R.1 Sensitivity analyses

Three sensitivity analyses probed the locked parameters with the most influence on the results. The terms defined for this study, such as the inference zone and the distance limit of the training set, are listed in Appendix A (Table A.1, under “Terms defined in this work”).

**Matching radius (10 µm).** Across a threefold span of the ground-truth-to-detection matching radius (5.0, 7.5, 10.0, 12.5, 15.0 µm), the four-feature LOO-CV mean AUC spanned only 0.0047 across the five radii. This span is more than an order of magnitude smaller than the ±0.066 per-donor standard deviation observed within any single radius. Pooled detection F1 in the 20 µm zone rose modestly from 0.183 to 0.199 as the radius widened, driven by recall (0.580 → 0.632) rather than precision (0.109 → 0.118). The locked 10 µm value sits roughly in the middle of the F1 range, and the sweep shows that the choice of radius within this span has a negligible effect on the four-feature reference classifier.

**Distance limit of the training set (40 µm).** A five-width sensitivity sweep (0, 5, 10, 20, 40 µm) of the distance limit of the Step 5 training set was run for both the four-feature baseline and the nine-feature classifier. The nine-feature classifier was much less sensitive to the distance limit (LOO-CV AUC changed by 0.066 across the full 0–40 µm sweep), while the four-feature baseline was highly sensitive to it (a change of 0.322). The four-feature baseline collapsed to near-random discrimination at the narrowest limits as the spatial feature loses its discriminative gradient close to the bone surface. The 40 µm locked default is a practical search distance around the bone surface, fixed in advance rather than chosen to maximize AUC.

**Default inference settings (asymmetric inference zone and 5th-percentile hematoxylin filter).** With the default inference settings disabled, the classifier osteocyte counts showed a significant per-10-year age trend (rate ratio (RR) 1.37, 95% confidence interval (CI) 1.10–1.70, $p = 0.004$) that the ground-truth counts did not. With the default inference settings enabled, the classifier’s osteocyte age effect was no longer significant (RR 1.211, 95% CI 0.998–1.470, $p = 0.053$), as in the ground-truth counts (RR 1.049, 95% CI 0.876–1.256, $p = 0.605$). The hematoxylin filter removes the same fraction of osteocyte predictions on every slide and so does not change rate ratios; the change comes from the asymmetric inference zone. The osteoblast age discordance reported in the main text (Results §3.6.2) was unchanged by the default inference settings.

#### S-R.2 The released classifier

The released classifier is a logistic regression on nine features, fitted on the training donors (Supplementary Methods S5). Its standardization values and coefficients are listed in Supplementary Table S4, and its three equations are given here.

Each feature value $x$ is standardized with its mean and standard deviation (SD) from Supplementary Table S4:

$$z = \frac{x - \text{mean}}{\text{SD}}$$

The classifier then computes the logit from the standardized values, where each subscript names a feature of Supplementary Table S4 (H, hematoxylin; E, eosin):

$$\text{logit} = -0.907 - 1.184\, z_{\text{distance}} + 0.483\, z_{\text{area}} - 0.112\, z_{\text{circularity}}$$

$$
\begin{aligned}
&- 0.046\, z_{\text{aspect ratio}} + 2.270\, z_{\text{H mean}} - 0.583\, z_{\text{H SD}} \\
&- 0.603\, z_{\text{E mean}} + 2.020\, z_{\text{E SD}} - 0.986\, z_{\text{H:E ratio}}
\end{aligned}
$$

The predicted probability that the nucleus is an osteoblast is the logistic function of the logit:

$$
P(\text{osteoblast}) = \frac{1}{1 + e^{-\text{logit}}}
$$

A nucleus is called an osteoblast when P(osteoblast) is above 0.5, that is, when the logit is above 0. Positive coefficients favor an osteoblast prediction. Values are copied from the released parameter file (`pipeline/step5_classification/model/classifier_parameters.yaml`, release v1.0.0), where each feature is listed under the name given in parentheses in Supplementary Table S4, and the intercept is −0.9072. Stain features are in OD units from the fixed-matrix deconvolution (Supplementary Methods S4), so they can be negative.

### Supplementary Figures and Tables

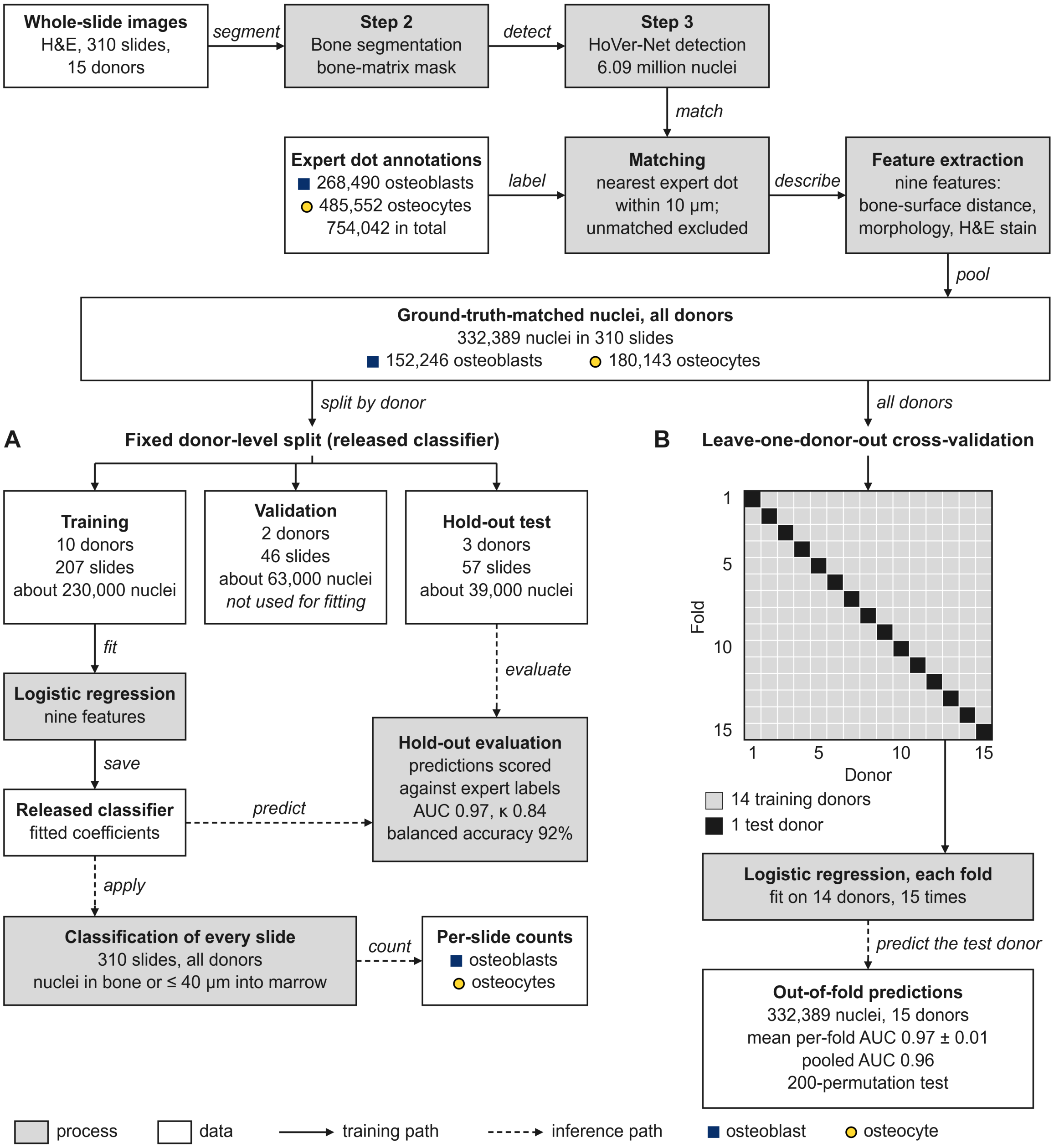



#### Supplementary Figure S1: Training and validation of the classifier that labels each detected nucleus as an osteoblast or an osteocyte

*Each detection is matched one-to-one to the nearest expert dot within 10 µm and inherits its label. Unmatched detections are excluded. Nine features are computed for each matched nucleus: its distance to the bone surface, its morphology, and its hematoxylin and eosin (H&E) stain intensity (Supplementary Methods S3 to S5). Counts and performance values are those printed in the boxes.*

*(A) Fixed donor-level split. Donors were assigned to the three partitions with a fixed seed (42), and the classifier was fit with seed 1337. Because logistic regression has no tuned hyperparameters, the validation partition was not used for fitting or model selection. The hold-out test partition is not used to fit the classifier, only to evaluate it, although its three donors also informed feature selection under LOO-CV (main text, Results §3.5). At inference, the released classifier labels every nucleus in the bone and within 40 µm of the bone surface on the marrow side. Applying the classifier to a slide does not refit it.*

*(B) Leave-one-donor-out cross-validation (LOO-CV). Each donor is the test donor exactly once, and the 15 folds together give one out-of-fold prediction for every matched nucleus. Per-fold area under the receiver operating characteristic curve (AUC) values are summarized in Figure 3B, and the permutation test is shown in Figure 3C. LOO-CV uses all 15 donors, including the validation and hold-out donors of panel A, so the estimates of panels A and B are not independent.*

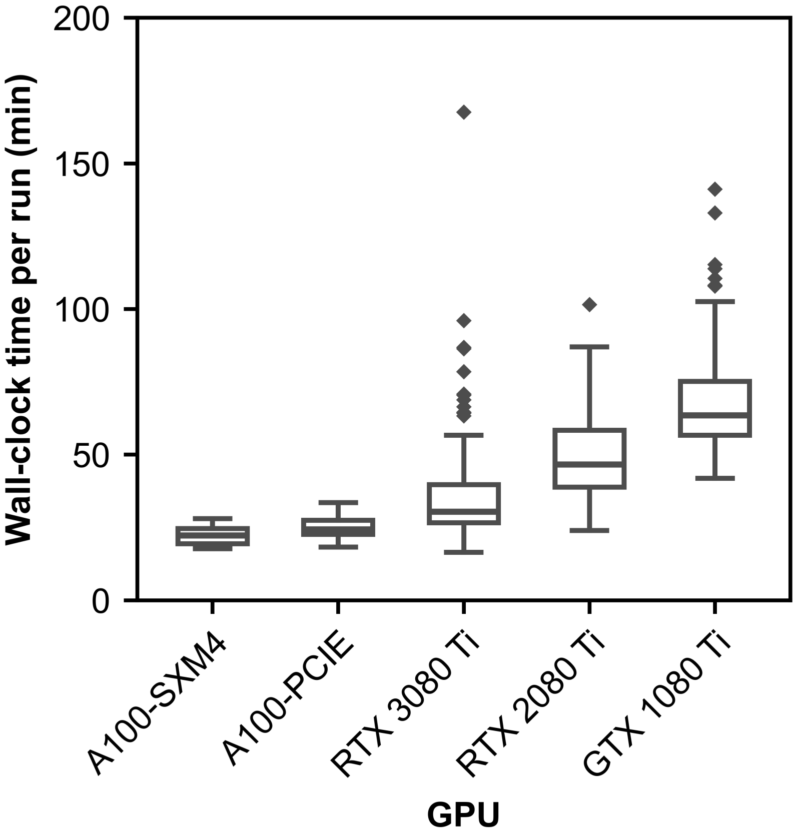


#### Supplementary Figure S2: Detection runtime by graphics processing unit (GPU)

*Wall-clock time for one completed HoVer-Net detection run, by device model. Boxes show the interquartile range and the median; whiskers extend to the most extreme run within 1.5 times the interquartile range, and runs beyond them are gray diamonds. Each point is one completed run, not one slide. Thirty-four slides from three donors were deliberately re-timed across several device models as a hardware benchmark, so the 310-slide cohort yields 401 timed runs (A100-SXM4 $n = 12$, A100-PCIE $n = 32$, RTX 3080 Ti $n = 105$, RTX 2080 Ti $n = 105$, GTX 1080 Ti $n = 147$). Median times range from 22 to 63 minutes. Within each device, run time rose with the area of the region of interest (Spearman $\rho$ 0.53 to 1.00; main text, Results §3.3). Detection (Step 3) runs under CUDA 11.6 on all devices shown; the separate GPU constraint on bone segmentation (Step 2) is described in Appendix B, Section B.3.7.*

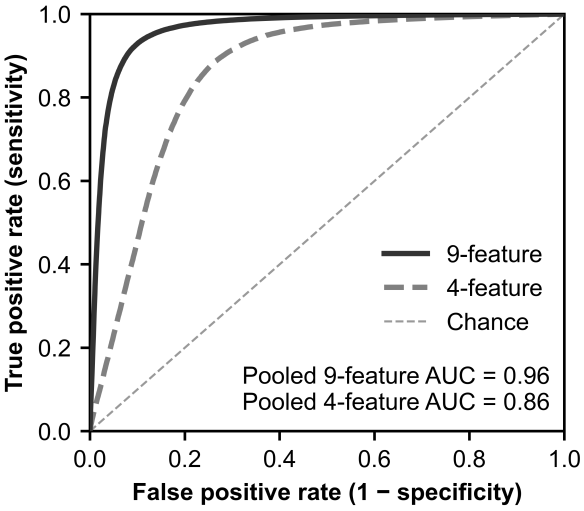


#### Supplementary Figure S3: Contribution of the stain-intensity features to classification

*Comparison of the nine-feature classifier with a four-feature reference classifier of the same specification without the five stain-intensity features (from Ruifrok and Johnston color deconvolution of hematoxylin and eosin (H&E) staining). The reference keeps bone-surface distance and three nuclear-morphology features. The curves are receiver operating characteristic (ROC) curves of the pooled out-of-fold predictions of leave-one-donor-out cross-validation (LOO-CV). The nine-feature classifier (solid line, the same curve as Figure 3A) has a pooled area under the curve (AUC) of 0.96, and the four-feature reference (dashed line) 0.86. Across the 15 held-out donors, every donor scores higher with the stain-intensity features, by 0.03 to 0.23. The mean per-fold AUC rises from 0.87 to 0.97, and the between-donor standard deviation falls about six-fold, from 0.066 to 0.011.*

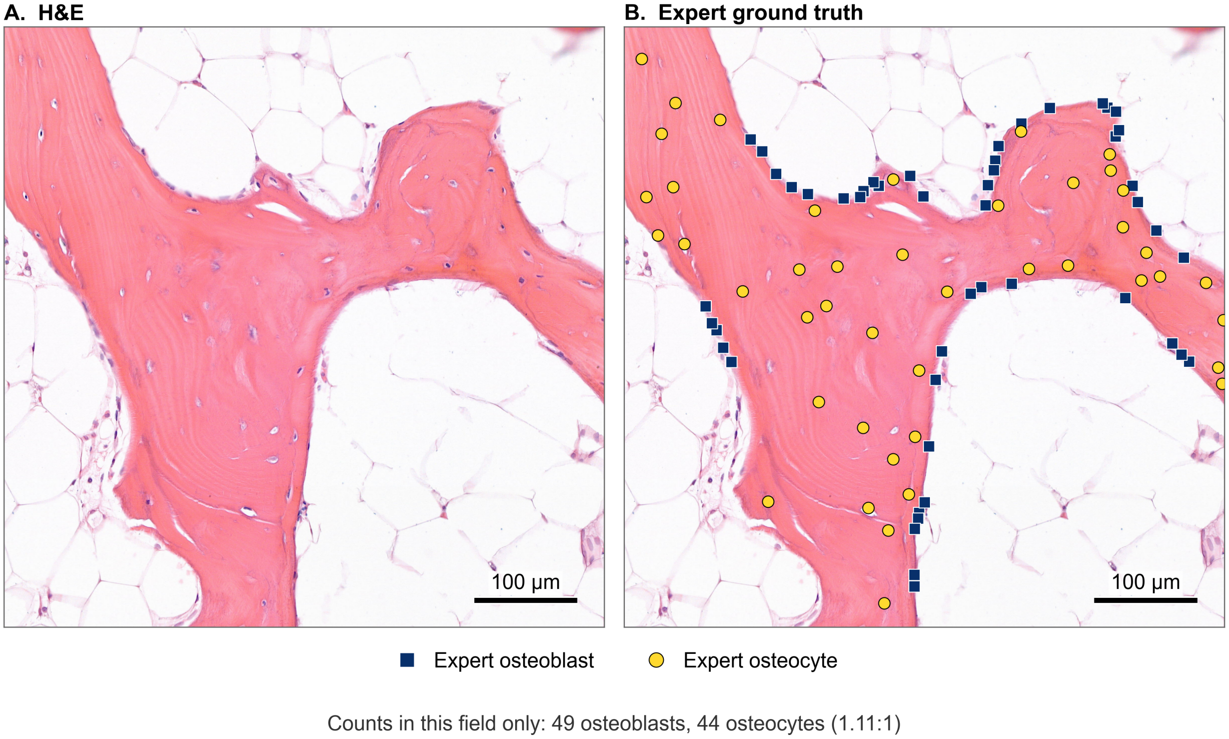


#### Supplementary Figure S4: Expert annotations in an example field

*Hematoxylin and eosin (H&E) field of trabecular bone with its expert annotations. (A) Raw H&E. (B) The same field with expert ground-truth dot annotations: 49 osteoblasts (navy squares) and 44 osteocytes (yellow circles). The field is 582 µm across. The counts and the osteoblast-to-osteocyte ratio printed below the panels (1.11:1) apply to this field only and differ from the ratios of whole images. Scale bars, 100 µm.*

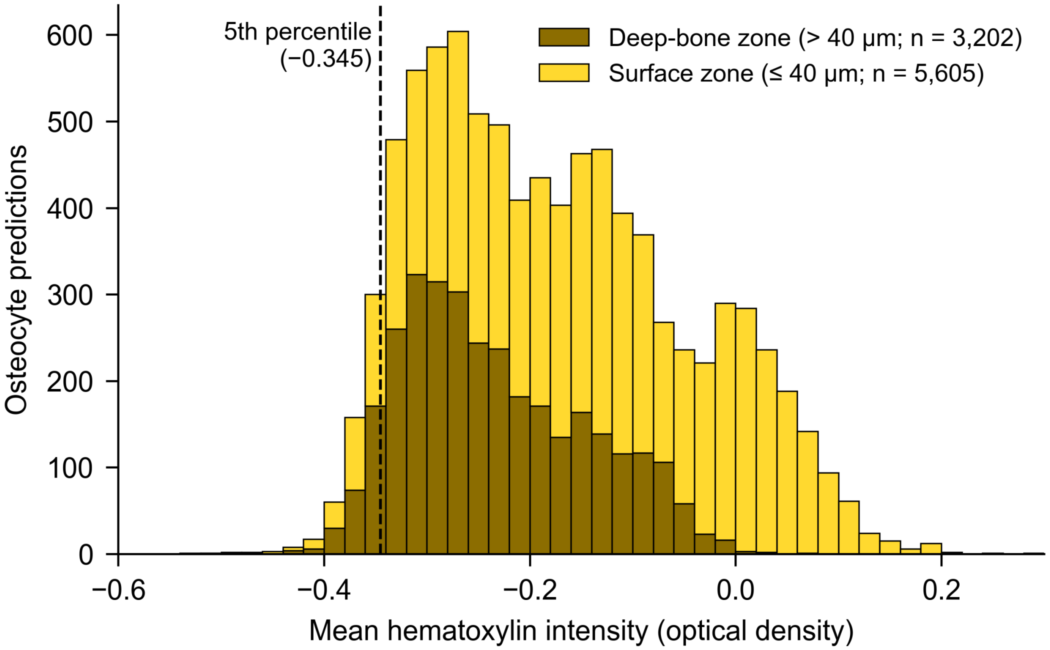


#### Supplementary Figure S5: Mean hematoxylin intensity of the osteocyte predictions on one slide

*Distribution of mean hematoxylin intensity (optical density) among the 8,807 osteocyte predictions on slide BONE_0163, before the hematoxylin filter is applied. Bars are stacked: predictions in the deep-bone zone (more than 40 µm from the bone surface; n = 3,202) and predictions in the surface zone (within 40 µm; n = 5,605). The dashed line marks the 5th percentile of the slide’s own distribution (−0.345), the cut-off of the default hematoxylin filter. The 441 predictions to its left are removed by the filter (Supplementary Discussion S-D.4).*

### Supplementary Table S1. Tissue-class labels of the segmentation tool (Step 2 bone segmentation)

| Label | Tissue class |
| --- | --- |
| 0 | Background / outside ROI |
| 2 | Bone core (bone matrix) |
| 6 | Ambiguous bone-like / trabecular edge |
| 1, 3, 4, 5 | Other tissue classes (marrow, artifacts) |

### Supplementary Table S2. Per-donor dataset summary

Osteoclast polygon annotations are not listed in this table. Supplementary Table S3 summarizes them across the 7 donors that carry them (Table S3A) and per annotated slide (Table S3B).

| Donor ID | Blocks | Slides[2] | Osteoblasts[1] | Osteocytes[1] |
| --- | --- | --- | --- | --- |
| donor 1 | 2 | 6 | 4,000 | 7,000 |
| donor 2 | 3 | 20 | 30,000 | 55,000 |
| donor 3 | 4 | 9 | 8,000 | 15,000 |
| donor 4 | 8 | 25 | 19,000 | 45,000 |
| donor 5 | 6 | 27 | 27,000 | 67,000 |
| donor 6 | 8 | 23 | 10,000 | 26,000 |
| donor 7 | 8 | 24 | 40,000 | 38,000 |
| donor 8 | 8 | 24 | 14,000 | 21,000 |
| donor 9 | 6 | 19 | 17,000 | 50,000 |
| donor 10 | 7 | 24 | 15,000 | 30,000 |
| donor 11 | 8 | 24 | 13,000 | 18,000 |
| donor 12 | 8 | 24 | 12,000 | 17,000 |
| donor 13 | 8 | 22 | 23,000 | 38,000 |
| donor 14 | 7 | 18 | 10,000 | 27,000 |
| donor 15 | 7 | 21 | 26,000 | 29,000 |
| **Total** | **98** | **310** | **268,490** | **485,552** |

[1] Ground-truth dot annotations (Osteoblast, Osteocyte) parsed from the Automated Slide Analysis Platform (ASAP) [7] XML file of each slide and summed across the donor's slides. Per-donor counts are rounded to the nearest 1,000; the totals are exact.

[2] Slides were digitized on two 3DHISTECH Pannoramic 1000 units of the same model (20× objective, 0.2426 µm/pixel).

### Supplementary Table S3. Osteoclast descriptive spatial summary

Osteoclasts were annotated as polygons (not centroid dots) on a subset of the cohort: 366 polygons across 51 slides from 7 of 15 donors. Because coverage is uneven and only 7 donors contribute, osteoclasts are excluded from the main generalized estimating equation (GEE) sex/age model (Step 6) and from the Step 5 osteocyte/osteoblast classifier. They are reported here as a descriptive summary only. The biological expectation, that osteoclasts sit on or very near the trabecular bone surface, is consistent with the slide-level median-of-medians bone-surface distance of 14.0 µm across the 51 annotated slides. Individual polygons lie between 0 and 173.8 µm from the segmented bone surface (Supplementary Table S3B), and polygons far from the surface were not prioritized during annotation.

**Exclusion from primary analyses.** Osteoclasts are not included in the main GEE sex/age model (Step 6) or in the Step 5 classifier. Rationale: (i) annotations exist for only 7 of 15 donors with uneven slide coverage, underpowering donor-level inference. (ii) Osteoclasts are morphologically distinct polygons rather than centroid dots and are expected at or near bone surfaces. They are therefore not separable from osteoblasts by bone-surface distance, the spatial feature of the classifier. The classifier's two strongest features are stain-derived (mean hematoxylin intensity and eosin variability), followed by bone-surface distance (main text, Results §3.5), so no single spatial feature drives the classification.

#### Supplementary Table S3A. Cohort summary (7 donors with osteoclast annotations)

Columns: number of slides with at least one osteoclast polygon, total polygons across those slides, median of per-slide median bone-surface distances (µm), and interquartile range (IQR) across per-slide medians (µm). The single row summarizes the 7 donors with osteoclast annotations; the other 8 donors have none. The polygons are concentrated in a few donors, which is one of the reasons osteoclasts are held out of the primary GEE.

| Donors | n slides | Total polygons | Median of slide medians (µm) | IQR of slide medians (µm) |
| --- | --- | --- | --- | --- |
| 7 (all donors with osteoclast annotations) | **51** | **366** | **14.0 (cohort)** | **n/a** |

#### Supplementary Table S3B. Per-slide summary (51 annotated slides)

Columns: public slide ID (as in the released dataset [8] and its file `precomputed_public/osteoclast_counts.csv`), number of osteoclast polygons on the slide, and the median, minimum, and maximum centroid-to-bone-surface distance (µm) across those polygons. Rows are ordered by slide ID and do not identify the donor.

| Slide | n polygons | Median (µm) | Min (µm) | Max (µm) |
| --- | --- | --- | --- | --- |
| BONE_0010 | 9 | 15.5 | 0.0 | 52.8 |
| BONE_0016 | 25 | 28.3 | 11.0 | 173.8 |
| BONE_0018 | 1 | 8.7 | 8.7 | 8.7 |
| BONE_0019 | 17 | 23.3 | 11.0 | 67.9 |
| BONE_0032 | 2 | 42.4 | 16.0 | 68.8 |
| BONE_0035 | 39 | 20.9 | 3.9 | 151.0 |
| BONE_0039 | 1 | 7.8 | 7.8 | 7.8 |
| BONE_0041 | 19 | 23.3 | 0.0 | 66.1 |
| BONE_0046 | 1 | 8.7 | 8.7 | 8.7 |
| BONE_0048 | 1 | 0.0 | 0.0 | 0.0 |
| BONE_0050 | 7 | 24.9 | 8.7 | 45.4 |
| BONE_0059 | 10 | 7.1 | 0.0 | 19.4 |
| BONE_0071 | 1 | 7.8 | 7.8 | 7.8 |
| BONE_0077 | 9 | 40.5 | 8.7 | 107.1 |
| BONE_0083 | 1 | 3.9 | 3.9 | 3.9 |
| BONE_0097 | 2 | 3.9 | 0.0 | 7.8 |
| BONE_0103 | 2 | 8.6 | 5.5 | 11.6 |
| BONE_0106 | 6 | 14.1 | 7.8 | 52.8 |
| BONE_0115 | 1 | 7.8 | 7.8 | 7.8 |
| BONE_0128 | 5 | 7.8 | 5.5 | 51.1 |
| BONE_0129 | 1 | 24.5 | 24.5 | 24.5 |
| BONE_0132 | 5 | 14.0 | 3.9 | 36.6 |
| BONE_0144 | 9 | 20.9 | 15.5 | 159.9 |
| BONE_0154 | 18 | 18.4 | 5.5 | 85.5 |
| BONE_0156 | 2 | 17.9 | 11.0 | 24.9 |
| BONE_0163 | 9 | 11.6 | 7.8 | 23.6 |
| BONE_0173 | 1 | 40.0 | 40.0 | 40.0 |
| BONE_0187 | 2 | 7.8 | 3.9 | 11.6 |
| BONE_0188 | 16 | 19.4 | 7.8 | 71.4 |
| BONE_0196 | 21 | 15.5 | 0.0 | 87.2 |
| BONE_0197 | 4 | 19.3 | 0.0 | 71.6 |
| BONE_0204 | 1 | 3.9 | 3.9 | 3.9 |

| Slide | n polygons | Median (µm) | Min (µm) | Max (µm) |
| --- | --- | --- | --- | --- |
| BONE_0214 | 8 | 19.6 | 5.5 | 35.8 |
| BONE_0215 | 1 | 20.9 | 20.9 | 20.9 |
| BONE_0218 | 20 | 21.0 | 7.8 | 166.0 |
| BONE_0222 | 1 | 8.7 | 8.7 | 8.7 |
| BONE_0238 | 27 | 16.5 | 0.0 | 54.9 |
| BONE_0249 | 2 | 7.4 | 3.9 | 11.0 |
| BONE_0251 | 1 | 3.9 | 3.9 | 3.9 |
| BONE_0253 | 3 | 31.3 | 15.5 | 40.0 |
| BONE_0256 | 2 | 9.4 | 7.8 | 11.0 |
| BONE_0270 | 15 | 15.5 | 3.9 | 128.6 |
| BONE_0284 | 1 | 7.8 | 7.8 | 7.8 |
| BONE_0293 | 8 | 7.1 | 0.0 | 22.0 |
| BONE_0295 | 4 | 11.6 | 3.9 | 23.3 |
| BONE_0297 | 5 | 14.0 | 3.9 | 36.6 |
| BONE_0300 | 1 | 3.9 | 3.9 | 3.9 |
| BONE_0303 | 12 | 12.5 | 7.8 | 55.6 |
| BONE_0305 | 2 | 31.0 | 23.6 | 38.4 |
| BONE_0307 | 1 | 7.8 | 7.8 | 7.8 |
| BONE_0310 | 4 | 7.1 | 5.5 | 23.6 |

### Supplementary Table S4. The released OsteoVision classifier

Standardization values (mean and SD) and coefficients of the nine features of the released classifier. The parameter-file name of each feature is given in parentheses. The equations that use these values are given in Supplementary Results S-R.2.

| Feature (parameter-file name) | Unit | Mean | SD | Coefficient |
| --- | --- | --- | --- | --- |
| Distance to bone surface (`bone_surface_dist_um`) | µm | 17.00 | 11.44 | −1.184 |
| Nuclear area (`area_px2`) | $pixels^2$ at 0.2426 µm/pixel | 265.9 | 194.8 | +0.483 |
| Circularity (circularity) | none | 0.6257 | 0.1521 | −0.112 |
| Bounding-box aspect ratio (`bbox_eccentricity`) | none | 0.6811 | 0.1980 | −0.046 |
| Hematoxylin intensity, mean (`H_mean`) | optical density | −0.2133 | 0.1197 | +2.270 |
| Hematoxylin intensity, SD (`H_std`) | optical density | 0.1509 | 0.0750 | −0.583 |
| Eosin intensity, mean (`E_mean`) | optical density | 0.2767 | 0.0728 | −0.603 |
| Eosin intensity, SD (`E_std`) | optical density | 0.1372 | 0.0615 | +2.020 |
| Hematoxylin:eosin ratio (`HE_ratio`) | none | −0.7393 | 0.3402 | −0.986 |

### Supplementary Discussion

#### S-D.1 Classifier performance: cohort-size and donor-drift detail

On the full 310-slide cohort, the four-feature classifier reached a single-split AUC of 0.865 and a LOO-CV mean of 0.8739, with a four-feature random-forest reference at 0.8822. The between-donor standard deviation of the held-out AUC is 0.057 on the four-feature random-forest baseline and 0.066 on the four-feature logistic classifier, against 0.011 on the nine-feature logistic classifier, whose per-donor AUC ranges from 0.94 to 0.98. Feature-distribution drift, measured as the Kolmogorov–Smirnov distance of each donor against the rest of the cohort, correlates with AUC at r near −0.36 on the four-feature baseline, indicating a modest association.

As in Results §3.5, the stain-space features raise the held-out LOO-CV AUC of every donor, in the random-forest family (which also used the mean patch intensity as a tenth feature) as well as the logistic family.

#### S-D.2 Feature selection, the excluded leak-prone feature, and the single-feature fallback

An earlier feature set included a nucleus-size feature from HoVer-Net's post-processing that was numerically correlated with bone-surface distance. Although it achieved marginal gains, we excluded it because it did not generalize and because it obscured the biological interpretation. The nine per-feature logistic coefficients are reported in full (Figure 3D); the three largest by magnitude are mean hematoxylin (+2.27), eosin standard deviation (+2.02), and bone-surface distance (−1.18). A single-feature fallback using only bone-surface distance is retained for the flat-format HoVer-Net JSON path, in which contour polygons and per-nucleus pixels are not available. Its learned decision boundary of about 15 µm is interpretable as a distance from the bone surface. With nine features fitted on about 230,000 nuclei, overfitting at the nucleus level is unlikely; generalization across donors is assessed by LOO-CV.

#### S-D.3 Empty-lacuna mechanism: standardized coefficients and decision rule

The nine-feature logistic regression has standardized coefficients, with the convention that positive coefficients tend towards an osteoblast prediction and negative coefficients towards an osteocyte prediction, as listed in Supplementary Table S4 and Figure 3D.

The linear decision rule says, for a deep-bone detection, “a nucleus is assigned as an osteocyte unless it stains darkly with hematoxylin and has rough eosin texture.” This decision rule is consistent with osteoblasts being surface cells with strongly stained nuclei, and with osteocytes being matrix-embedded cells whose patch-averaged hematoxylin signal is lowered by the surrounding bone matrix.

An empty lacuna deep inside a trabecula has the same bone-surface distance as a real osteocyte, since both register as far from any bone edge. The negative spatial coefficient therefore drives them both towards the osteocyte side of the decision boundary. The intensity features ought to distinguish them: a real osteocyte nucleus stains with hematoxylin, shifting its mean hematoxylin signal higher relative to the bone-matrix background, whereas an empty lacuna does not. However, if HoVer-Net's contour traces the rim of the lacuna rather than the (absent) nucleus, the patch the classifier inspects mixes lacunar void with surrounding matrix and the hematoxylin signal is diluted. The mean hematoxylin value of the empty lacuna then becomes close to that of a real osteocyte, so the classifier can confuse the two; the hematoxylin filter uses the difference that remains (S-D.4).

#### S-D.4 Empty-lacuna empirical separation (one slide, BONE_0163)

An analysis of all 33,252 HoVer-Net detections on one slide (BONE_0163), as classified by Step 5 of the released pipeline (release v1.0.0), is consistent with the empty-lacuna mechanism of S-D.3, in which empty lacunae deep in the matrix are classified as osteocytes but carry a lower hematoxylin signal than real osteocyte nuclei (Supplementary Table S5).

***Supplementary Table S5.*** *Predicted classes and mean hematoxylin intensity on slide BONE_0163. Number of detections (n) and the median and 5th percentile (p5) of mean hematoxylin intensity (OD units) for each predicted class, across all 33,252 HoVer-Net detections on the slide. Osteocyte predictions are counted before the hematoxylin filter is applied.*

| Predicted class | n | Mean hematoxylin (median) | Mean hematoxylin (p5) |
| --- | --- | --- | --- |
| Osteoblast prediction | 18,554 | +0.014 | −0.104 |
| Osteocyte prediction (all) | 8,807 | −0.190 | −0.345 |
| ⤷ surface zone (≤ 40 µm) | 5,605 | −0.145 | −0.338 |
| ⤷ deep-bone zone (> 40 µm) | 3,202 | −0.250 | −0.353 |
| unclassified, outside the inference zone | 5,891 | +0.040 | −0.025 |

Two patterns are notable. First, osteocyte predictions deep in the bone (more than 40 µm from the surface) have a lower mean hematoxylin signal than osteocyte predictions in the surface zone (median −0.250 versus −0.145), a difference of about 0.10 in the unmixed hematoxylin channel. Part of this deep-versus-surface difference is genuine: a real osteocyte deep in dense bone has its hematoxylin signal diluted by the surrounding matrix more than a surface osteocyte in less dense bone-edge tissue. The rest of the deep-versus-surface difference is consistent with empty lacunae, which contain no nucleus and therefore take up little hematoxylin. Second, the mean hematoxylin values of all osteocyte predictions on the slide have two main peaks, near −0.28 and −0.14, and a smaller third peak near 0.00 among the surface-zone predictions (Supplementary Figure S5).

**Filter behavior.** Trimming the bottom 5% of the slide's own osteocyte-prediction hematoxylin distribution drops 441 detections. Of those drops, 52% are deep-bone predictions (the population in which empty lacunae concentrate) and 48% lie within 40 µm of the surface, even though deep-bone predictions are only 36% of the osteocyte predictions. The hematoxylin filter therefore disproportionately targets the sub-population in which empty lacunae are most likely. Crucially, the filter removes no osteoblast predictions; the slide-relative percentile is computed from the osteocyte distribution alone. The osteoblast counts are therefore unchanged. Classifier osteocyte counts, including some in the surface zone, are reduced (Supplementary Results, default inference settings). The ground-truth counts behind Table 3 are not filtered.

#### S-D.5 Per-donor decomposition of the osteoblast age discordance

A per-donor decomposition of the classifier-versus-ground-truth osteoblast disagreement indicates that the discordance is neither a pure outlier nor a pure systematic shift. For each donor, we computed the z-score of the classifier osteoblast density and the z-score of the ground-truth osteoblast density. Each z-score is the donor’s density minus the cohort mean, divided by the standard deviation across donors. The discordance score is the classifier z-score minus the ground-truth z-score. This score was correlated with donor age. Across all 15 donors, the correlation was not significant (Pearson $r = +0.26$, $p = 0.35$). One donor runs against the cohort trend: it combines a high ground-truth osteoblast density with a low classifier-to-ground-truth density ratio. Without this donor, the correlation is higher but still not significant in the remaining 14 donors ($r = +0.40$, $p = 0.15$). The analysis is `paper/analyses/investigate_ob_age_discordance.py` in the code repository (release v1.0.0). The classifier weights mean hematoxylin heavily, so an age-correlated hematoxylin shift would propagate into osteoblast predictions.

### Appendix A. Glossary of computational terms

***Table A.1.*** *Glossary of computational terms.*

#### Imaging and slides

| Term | Definition |
| --- | --- |
| Color (stain) deconvolution | A calculation that separates a stained image into its component stains, here hematoxylin and eosin, using the fixed Ruifrok–Johnston stain matrix [4]. |
| Image pyramid; pyramidal TIFF | An image file that stores the same picture at several resolutions, so software can read a coarse or a detailed version as needed. A pyramid level is one such resolution. |
| Mask (segmentation mask) | An image of the same size as the slide in which each pixel holds a label, for example bone or not bone. Masks are the output of segmentation. |
| Optical density | A measure of how much light a stained pixel absorbs. It is the intensity scale used after deconvolution. |
| Region of interest (ROI) | A sub-area of an image selected for analysis, here the annotated area around the reference section, which contains the bone trabeculae and the marrow between them. |
| Resolution; microns per pixel (mpp) | The physical size corresponding to one image pixel, in micrometers. A smaller value indicates a more detailed image. |
| Whole-slide image (WSI) | A high-resolution digital scan of an entire glass histology slide, viewable at several magnifications. |

#### Deep learning and detection

| Term | Definition |
| --- | --- |
| Convolutional neural network (CNN) | A deep-learning network designed for images, which learns local visual patterns. |
| Deep learning | A family of machine-learning methods that learn patterns directly from data using multilayered networks. |
| Dot annotation | A single point placed by an expert on a cell, recording its location and cell type. |
| Euclidean distance transform | A calculation that gives, for every pixel, the straight-line distance to the nearest target pixel. It is used here for the distance from a nucleus to the bone surface. |

| **Term** | **Definition** |
| --- | --- |
| Greedy nearest-neighbor matching | A rule that pairs each detected point with the closest reference point, one to one. |
| Ground truth | The reference labels provided by human experts, against which automated results are compared. Here, expert dot annotations of osteoblast and osteocyte nuclei, together with osteoclast polygon annotations. Counts from these annotations are called ground-truth counts or expert counts. |
| Nucleus detection (nuclear detection) | Locating the center of every cell nucleus in an image. |
| Segmentation | Labeling each pixel of an image by tissue class, here separating the bone matrix from the rest. |
| Weights; pretrained | The numbers that a deep-learning tool learns from its training images. A pretrained tool has weights already learned on another dataset. |

#### Classification and features

| Term | Definition |
| --- | --- |
| Classification; classifier | Assigning each detected nucleus to a category, here osteoblast or osteocyte. The classifier is the statistical method that performs the assignment. |
| Feature | A measured property of a nucleus used as input to the classifier, for example its area or its staining intensity. |
| Feature extraction | Computing those measured properties for each nucleus. |
| Hyperparameter | A setting that controls how a model is trained. It is fixed before training rather than learned from the data. |
| Logistic regression | A statistical model that predicts the probability of a category from a weighted sum of features. |
| Standardized coefficient | A feature's weight rescaled so that weights are directly comparable in size. A larger magnitude indicates a more influential feature. |

#### Performance metrics

| Term | Definition |
| --- | --- |
| Area under the receiver operating characteristic curve (ROC-AUC) | The probability that the classifier ranks a random positive case above a random negative case. A value of 1.0 is perfect and 0.5 is chance. |
| Balanced accuracy | Accuracy averaged across the classes, which corrects for unequal class sizes. |
| Cohen's kappa | Agreement between two sets of labels, corrected for the agreement expected by chance. |
| F1 score | A single score that combines precision and recall as their harmonic mean, which is weighted towards the lower of the two values. |
| Precision | Of the items flagged as positive, the fraction that are correct. |
| Recall | Of the items that truly belong to a class, the fraction the method found. |

#### Validation

| Term | Definition |
| --- | --- |
| Leave-one-donor-out cross-validation (LOO-CV) | Repeatedly training on all donors but one and testing on the held-out donor, so the reported performance reflects how well the classifier generalizes to a donor held out of training, rather than one it was trained on. |
| Permutation test | Shuffling the labels many times to build a distribution of results expected under no real effect, then checking how unlikely the true result is by comparison. |
| Random seed | A fixed starting value for random-number generation that makes a computation reproducible. |

| Term | Definition |
| --- | --- |
| Train, validation, and test split | Dividing the data into a part used to fit a model, a part set aside for tuning (unused here), and a held-back part used to assess it. |

#### Statistical modeling

| Term | Definition |
| --- | --- |
| Confidence interval | A range that would contain the true value in a stated percentage of repeated studies, here 95%. |
| Generalized estimating equations (GEE) | A regression method for grouped or repeated measurements that accounts for correlation within a group, here the several images taken from one donor, grouped further by tissue block. |
| Negative binomial | A distribution for count data suited to counts that vary more than a Poisson model allows, a situation called overdispersion. |
| Offset (log-offset) | A model term that scales counts by an exposure, here bone area, so the model describes cell density rather than raw count. |
| Poisson model | A model for count data in which the variance equals the mean. Counts that vary more than this are called overdispersed. |
| Rate ratio | The ratio of an outcome rate between two groups. A value of 1.0 means no difference, and a value above 1.0 means the rate is higher in the first group. |

#### Software and reproducibility

| Term | Definition |
| --- | --- |
| Configuration cell | The first cell of each notebook, which holds the input and output folder locations. |
| Docker container | A self-contained software package that bundles a program with everything it needs to run. |
| Graphics processing unit (GPU); central processing unit (CPU) | The GPU is an advanced processor that runs deep-learning tools quickly. The CPU is the main processor of any computer. |
| Notebook; Jupyter notebook | An interactive document in which an analysis step is run and its output is displayed. |
| Terminal | A text window in which computer commands are typed. |

#### Named tools and datasets

| Term | Definition |
| --- | --- |
| ASAP | Automated Slide Analysis Platform, the free whole-slide image viewer used for the expert annotations and for viewing the results [7]. |
| HoVer-Net | The general-purpose nucleus-detection tool used for detection [1]. |
| PanNuke | A public, pan-cancer dataset of annotated nuclei, on which HoVer-Net's pretrained weights were trained [2]. |
| Segmentation tool of van Eekelen et al. | The deep-learning tool used for bone tissue segmentation [3]. |

#### Terms defined in this work

| Term | Definition |
| --- | --- |
| Bone area | The area of segmented bone matrix within the ROI, in $mm^2$, used as the denominator of all cell densities. |
| Bone surface | The boundary of the segmented bone matrix (label 2, the bone class of the segmentation mask), from which every bone-surface distance is measured. |
| Bone-proximity zone | The bone and the marrow within 20 or 40 µm of the bone surface, on either side, in which detections are evaluated (Step 4). |
| Classifier counts | Per-slide counts of osteoblasts and osteocytes from the trained classifier. They include every detection in the inference zone that passes the hematoxylin filter, including nuclei that the experts did not mark, so they are higher than expert counts. |
| Classifier predictions | The class, osteoblast or osteocyte, that the classifier assigns to each detected nucleus in the inference zone. |
| Default inference settings | The settings that are applied whenever the classifier is run: the inference zone and the hematoxylin filter. |
| Distance limit of the training set | The 40 µm distance from the bone surface, on either side, within which nuclei are used to train the classifier. |
| Hematoxylin filter | A default inference setting that removes, on each slide, the 5% of osteocyte predictions with the lowest mean hematoxylin intensity, to suppress empty lacunae. |
| Inference | Running a trained tool on new images to produce its output. |
| Inference zone | All segmented bone plus the marrow within 40 µm of the bone surface, in which the trained classifier labels nuclei when it is run on new images. Unlike the distance limit of the training set, it includes osteocytes deeper than 40 µm inside the bone. |
| Released classifier | The classifier whose parameters are released with the code (Supplementary Results S-R.2 and Supplementary Table S4). It was fitted on the training donors. |

### Appendix B. User guide

OsteoVision is distributed as software that a bone researcher can run without needing to write or modify code. You will use two programs on your computer. The first is a terminal, which is a text window in which you type short commands. The terminal is described in Section B.1.1, and you will use it to install the software, download the containers, and start each step. The second is a web browser, in which the analysis runs inside interactive Jupyter notebooks (defined below). A third program, the free ASAP viewer, is needed only to mark the region of interest on your own images (Section B.3.2) and to view the results (Section B.4). Some instructions refer to files in the OsteoVision code repository on GitHub (https://github.com/glkoons/OsteoVision; see the Data Availability Statement of the main text). To obtain these files, open the repository page, click Code, then Download ZIP, and unzip the folder.

A few terms used throughout:

- **A Docker container** is a self-contained software package that bundles a program together with everything it needs to run. Because the container carries its own dependencies (the other programs and libraries the software needs in order to run), you do not need to assemble a programming environment or compile programs from source code.
- **A Jupyter notebook** is an interactive document in which an analysis step is run by selecting the step and pressing a Run button. You will read the notebook top to bottom and run it. You do not need to edit the code in it, apart from the configuration cell (defined below), which holds the input and output folder locations.
- **A configuration cell is the first cell of each notebook. It holds two folder locations: your input folder and your output folder. Every other location is referenced to these two.**

OsteoVision runs as six steps. Step 1 locates the region of interest (ROI). Step 2 segments the bone. Step 3 detects every nucleus and measures its distance to the bone surface. Step 4 compares the detections with the expert annotations. Step 5 classifies each nucleus as an osteoblast or an osteocyte. Step 6 runs the statistics. Table B.2 (Section B.3.6) lists the notebook and the main output of each step.

This guide has four parts. Section B.1 covers the installation, which the other parts need. Section B.2 reproduces the published results from the released dataset. Section B.3 runs OsteoVision on new images. Section B.4 shows the results in the ASAP viewer.

#### B.1 Installation guide

##### B.1.1 Install the prerequisites (one time)

- **Summary:** Install Docker Desktop, confirm you can open a terminal, and confirm Docker is running. A graphics processing unit (GPU) is needed only for bone segmentation and cell detection (Steps 2 and 3; see Section B.3.7).
  - **What a terminal is.** A terminal is a plain text window in which you type a command and press Enter. You can copy the commands directly from this guide.
  - **Open a terminal on Windows.** Click the Start menu, type PowerShell, and click “Windows PowerShell.” A window opens with a blinking cursor. That window is your terminal.
  - **Open a terminal on macOS.** Press Command and the space bar together to open Spotlight, type Terminal, and press Enter. A window opens with a cursor. That window is your terminal. (Terminal also lives in Applications, then Utilities.)

  - **Open a terminal on Linux.** Open the Terminal application.
  - **Install Docker Desktop.** In your web browser, go to the Docker website and download “Docker Desktop” for your operating system. Open the downloaded installer and follow the on-screen prompts, accepting the defaults. Restart the computer if asked. **Docker Desktop terms.** Docker Desktop is free for personal and educational use. Large organizations may need a paid Docker subscription; check with your IT department. On Linux, the open-source Docker Engine can be used instead.
  - **Start Docker Desktop.** Open Docker Desktop as you would any application, and wait until its status indicator shows that it is running. Docker must be running whenever you use OsteoVision.
  - **Confirm it works.** In the terminal, type `docker --version` and press Enter. A version number should appear.
  - **For the GPU steps (Steps 2 and 3).** The computer that runs them also needs an NVIDIA graphics driver and the NVIDIA Container Toolkit, which lets Docker use the GPU (see Section B.3.7).

##### B.1.2 Download the OsteoVision containers (one time)

- **Summary:** Pull the three pre-built OsteoVision containers from Docker Hub.
  - **Run the three downloads.** In the terminal, type each line in turn, pressing Enter after each and waiting for it to finish:

```
docker pull docker.io/glkoons/osteovision-boneseg:v4.1.1
docker pull docker.io/glkoons/osteovision-celldetect:v1.2
docker pull docker.io/glkoons/osteovision-analysis:v1.5.1
```

    **What is happening.** Each line downloads one pre-built container. The downloads are large and may take several minutes each. These commands will only be needed once.

  - **Confirm.** Type `docker images` and press Enter. The three OsteoVision containers should be listed. (Docker calls the downloaded containers “images”.)
  - **Internet needed.** The containers are available only through `docker pull`; no container files are offered for download.

#### B.2 Guide to reproducing the published results

This part is for readers who want to check the published results rather than analyze new images. The released dataset [8] (Radboud Data Repository, https://doi.org/10.34973/qr4n-5x28) holds the 310 whole-slide images, the expert annotations, and the outputs of the two GPU steps: the Step 2 bone-segmentation masks and the Step 3 HoVer-Net detections. With these files, the remaining steps run on the central processing unit (CPU) of a normal computer, without a GPU. First install Docker and download the analysis container (Section B.1).

##### B.2.1 Download the dataset

In the Radboud Data Repository, the dataset is called a collection. Request access to it there, and download it. Rename the downloaded folder to “collection”, change nothing inside it, and place it in an empty working folder. The collection holds the file `README.txt` and four folders: images, annotations, `precomputed_public`, and `figure_data`. The only file you may add to the collection later is `donor_metadata.csv` (Section B.2.4).

##### B.2.2 Run the CPU steps with one command

Open a terminal (Section B.1.1), type `cd` followed by a space and the file path location of the working folder (for example, `cd C:/Users/you/osteovision_work`), and press Enter. Then copy the command below exactly; you do not need to understand each part.

```
docker run --rm -v "$PWD:/work" -e PYTHONNOUSERSITE=1 \
  docker.io/glkoons/osteovision-analysis:v1.5.1 \
  python3 /app/scripts/run_cpu_path.py \
  --collection /work/collection --output /work/output
```

On Windows (PowerShell), type the command on one line, without the backslashes:

```
docker run --rm -v "${PWD}:/work" -e PYTHONNOUSERSITE=1 docker.io/glkoons/osteovision-analysis:v1.5.1 python3 /app/scripts/run_cpu_path.py --collection /work/collection --output /work/output
```

The command runs Step 1 (one ROI mask per slide), Step 4 (detection evaluation), and Step 5 (the released classifier applied to every detection, with the default inference settings). All 310 slides take about seven hours on one CPU, most of it in Step 1. To try a few slides first, add `--slides` followed by slide IDs to the end of the command (for example, `--slides BONE_0001 BONE_0010`). An interrupted run can be restarted with the same command, and slides that are already finished are not redone. The results are written to the output folder: the ROI masks to `step1_roi/roi_masks`, the detection evaluation to `step4_detection_eval`, and the classifier predictions and counts to `step5_classification/predictions` (`predicted_nuclei.csv` and `predicted_cell_counts.csv`).

##### B.2.3 What can be reproduced

Table B.1 lists what the released dataset reproduces on its own and what needs information that is not included with it. The dataset does not state which donor a slide comes from, and it holds no donor sex or age. The Data Availability Statement of the main text describes how to request the slide-to-donor key and the donor data. The scripts that draw the figures and that run the cross-validation and the sensitivity analyses are in the folders `paper/figures` and `paper/analyses` of the code repository (see `paper/README.md`).

***Table B.1.*** *Results that can be reproduced from the released dataset, alone or with information available on request.*

| What you have | What you can reproduce |
| --- | --- |
| The released dataset alone | Figure 1; the detection evaluation (Table 2 and Figure 2); the bone area of each slide; the classifier predictions and counts on all 310 slides; Supplementary Table S3; and Supplementary Figure S5 |
| The dataset and the slide-to-donor key | Also the per-donor summaries (Table 1 and Supplementary Table S2); the leave-one-donor-out validation of the classifier (Figure 3 and Supplementary Figure S3); and the donor-level split of Supplementary Figure S1 |
| The dataset, the key, and the donor sex and age | Also the sex and age models (Figures 4 and 5, Tables 3 and 4) and the sensitivity analyses of the Supplementary Results |

##### B.2.4 Continue in the notebooks

The command writes to the same folders as the notebooks. To continue with the statistics once you have the key and the donor data, fill in `donor_metadata.csv` (Section B.3.5), start the notebook environment with the collection as the input folder and the output folder of Section B.2.2 as the output folder (Section B.3.4), and run the Step 6 notebook. The Step 5 notebook retrains the classifier on a donor-level split, so reproducing the released coefficients exactly also needs the key.

#### B.3 Guide to running OsteoVision on new images

This part is for readers who want to analyze their own images. Install the software first (Section B.1).

Most new images have no expert dot annotations. In that case, you run Step 1, Step 2, and the detection of Step 3, and then only the first section of the Step 5 notebook, “Apply the classifier”. That section applies the released classifier. It writes the osteoblast and osteocyte counts of each slide to `predicted_cell_counts.csv`, and the prediction for each nucleus to `predicted_nuclei.csv`, both in the folder `step5_classification/predictions` of your output folder. You skip the `step3_cells` evaluation notebook, Step 4, the training section of Step 5, and Step 6, because they need expert dot annotations. If your images do have expert dot annotations, you can run all six steps to evaluate the detection, refit the classifier, and model the expert counts.

##### B.3.1 The workflow in three actions (for readers who want a quick overview)

1. **Install containers.** Install Docker Desktop, then download (pull) the three pre-built OsteoVision containers (`osteovision-boneseg`, `osteovision-celldetect`, and `osteovision-analysis`), as described in Section B.1.
2. **Arrange your folders.** Arrange your input folder as described in Section B.3.2. Each notebook's first cell already points to that folder and to an output folder. You do not need to set the analysis parameters yourself. Every analysis and statistical parameter (the processing magnification, the bone-label index, the 10 µm detection-matching radius, the 40 µm distance limit of the training set, and the classifier settings) is provided as a validated default fixed on the 310-slide development cohort. Two settings may need attention on new datasets:
   a. **Image resolution.** OsteoVision is validated at 0.24 µm/pixel. On the scanner used here, the 20× objective gives this pixel size; many other scanners give it only at 40×. What matters is the pixel size, not the objective. For another resolution, the setting `mpp_um_per_px` must be changed in the Step 5 configuration template in the code repository, and the results are not validated.
   b. **Tissue and species.** The classifier is validated only on human femoral head bone. A new species or tissue needs expert annotations to refit the classifier (Discussion §4.5). Changing any other default requires re-validation on your own annotated images.
3. **Run each step.** Open each step's notebook, check its first cell, and run the notebook from top to bottom. If you run Steps 4 and 6, one manual action is needed: you fill in a small table (one row per slide: slide, donor, sex, age, tissue block, section) that the detection-evaluation and statistics steps use. A template and instructions are provided.

The rest of this part expands each action into first-time-user detail.

##### B.3.2 Prepare your study folders

- **Summary:** Create an input folder for your images and an output folder for the results, and place your images and their annotation files in the input folder.
  - **Make the folders.** Using your file manager (File Explorer on Windows, Finder on macOS), create one folder for inputs and one for outputs, for example `osteovision_input` and `osteovision_output`.
  - **Add your images.** Inside the input folder, make a folder named images with one subfolder for each slide, named after the slide, and copy each slide into its subfolder (for example, `images/BONE_0001/BONE_0001.mrxs`). A `.mrxs` scan is stored as two items with the same name: a small `.mrxs` file and a folder that holds the image data. Copy both into the slide’s subfolder. OsteoVision reads any OpenSlide-compatible image file

format: `.mrxs` (3DHISTECH, as in the OsteoVision dataset), `.svs` (Aperio), `.ndpi` (Hamamatsu), and generic pyramidal (multi-resolution) `.tif` or `.tiff`. The notebooks look for `.mrxs` files by default. For another format, the setting `wsi_suffix` must be changed in the configuration templates of Steps 1, 2, 4, and 5 in the code repository; formats other than `.mrxs` have not been tested.

  - **Add the annotation files.** Each slide needs a companion annotation file (`.xml`) with the same name, made in the free ASAP viewer and containing one rectangular region of interest (drawn with the rectangle tool, as in Appendix C, Section C.2). Put the `.xml` files in a folder named annotations inside the input folder (for example, `annotations/BONE_0001.xml`).
  - **Note on file paths.** You type your computer's folder locations once, in the `docker run` command of Section B.3.4. Write them with forward slashes, even on Windows (for example `C:/Users/you/osteovision_input`).

##### B.3.3 Check the folder settings

- **Summary:** Each notebook's first cell holds two folder locations, `/data` for your input and `/output` for your results. These match the folders named in the `docker run` command of Section B.3.4, so you normally leave them as they are. You do not need to change the analysis settings. If you do, validate the results independently.
  - **What you set.** Nothing, if your input folder follows the layout of Section B.3.2. Inside the notebooks, your input folder is always `/data` and your output folder is always `/output`. Never type a location such as `C:/Users/...` there, because the notebook cannot see your computer's own folders.
  - **Leave the defaults alone.** Every analysis setting already has a validated default. You do not need to set the magnification, the bone-label index, the matching radius, the distance limit of the training set, or the classifier settings. The two exceptions are named in Section B.3.1.

##### B.3.4 Run each step

- **Summary:** Start the analysis container, open the address it prints in your web browser, then open each step's notebook, check the first cell, and run the whole notebook.
  - **Start the notebook environment.** In the terminal, run the following, replacing the two paths with your input and output folders:

```
docker run --rm -it -p 8888:8888 \
  -v /path/to/your/wsi/data:/data \
  -v /path/to/your/output:/output \
  docker.io/glkoons/osteovision-analysis:v1.5.1 \
  jupyter lab --no-browser --ip=0.0.0.0 --allow-root
```

On Windows (PowerShell), type the command on one line, without the backslashes:

```
docker run --rm -it -p 8888:8888 -v C:/path/to/your/wsi/data:/data -v C:/path/to/your/output:/output docker.io/glkoons/osteovision-analysis:v1.5.1 jupyter lab --no-browser --ip=0.0.0.0 --allow-root
```

The `-v` lines make your folders visible inside the container, and the command starts a Jupyter Lab server.

  - **Open it in your browser.** The terminal prints a web address that begins with `http://localhost:8888/lab?token=...` . Copy that full address into your web browser and press Enter. Jupyter Lab opens.
  - **Open the step's notebook.** In the file list, open the notebook for the step you are running (for example, `step1_roi/step1_roi.ipynb`).

  - **Check the first cell and run.** Check that the first cell reads `/data` and `/output`, then choose “Run All Cells” from the Run menu (or run each cell in order with Shift and Enter together). Wait for the notebook to finish. If a folder or file is missing, the notebook stops and names it.
  - **Steps 2 and 3 (segmentation and detection).** Bone segmentation (Step 2) and cell detection (Step 3) run in their own GPU containers, separately from the CPU analysis environment. For Step 2, you run the `step2_bone` notebook on a machine that has Docker and a compatible GPU. The notebook issues a standard `docker run` command that launches the bone-segmentation container for you, so you do not handle the container directly. For Step 3, you run the cell-detection container once with a single `docker run` command (or the provided cluster job script, `examples/slurm/step3_hovernet.sh`) to produce the cell-detection files. The commands for both steps are printed, for Linux, in `docs/quickstart.md` of the code repository (Sections 3b and 3c). The `step2_bone` notebook cannot be opened inside the analysis container. The GPU computer therefore needs its own Jupyter installation and a copy of the code repository, or you can type the Step 2 command from `docs/quickstart.md` directly. The `step3_cells` notebook then evaluates those files without a GPU. The other notebooks (Steps 1, 4, 5, and 6) run inside the CPU analysis container's Jupyter Lab. Steps 2 and 3 require a GPU (see Section B.3.7). On the GPU machine, the two folder locations in the first cell are folders on that machine, arranged in the same way.
  - **Which steps are notebooks.** Steps 1, 4, 5, and 6 are notebooks that you open in the analysis container’s Jupyter Lab and run with the same routine: check the first cell, then run all cells. The notebooks are `step1_roi`, `step4_evaluation` (folder `step4_detection_eval`), `step5_training` (folder `step5_classification`), and `step6_statistics`. Steps 2 and 3 run on the GPU computer, as described above; the `step3_cells` notebook then evaluates the detections without a GPU. Step 6 runs the entire final analysis (cell-count compilation, the statistical models, and the ground-truth-versus-classifier comparison) in one notebook.
  - **Check the output, then continue.** Confirm the step wrote its files to your output folder before starting the next step.

##### B.3.5 The one manual action (donor metadata)

- **Summary:** Fill in a small donor-metadata table. The detection-evaluation step (Step 4) and the statistics step (Step 6) read it. You need this table only if you run Step 4 or Step 6.
  - **Open the template.** Open the `donor_metadata.csv` template, which is in the folder `pipeline/step6_statistics` of the code repository (and inside the analysis container, in `/app/step6_statistics`), in any spreadsheet program.
  - **Fill in one row per slide.** Enter the slide’s file name without extension (`slide_id`), a donor label of your choice (`donor_id`), the donor’s sex (F or M) and age (in years), and the slide’s tissue-block and section identifiers.
  - **Save it in your input folder.** Save the file as `donor_metadata.csv` directly in your input folder, next to the images and annotations folders. Steps 4 and 6 find it there.
  - **Why this step is manual.** The donor variables come from your own records, not from the images, so they cannot be filled in automatically.

##### B.3.6 Outputs

- **Summary:** Each step writes its results to your output folder. The final steps produce the per-donor cell densities and the statistical model output. Table B.2 lists the key output of each step.

***Table B.2.*** *The six pipeline steps, their notebooks, and key outputs. Analysis parameters are not listed because they are provided as validated defaults.*

| Step | Notebook | What it does | Key output |
| --- | --- | --- | --- |
| 1 | `step1_roi.ipynb` | Locates the annotated region of interest (ROI) on each slide | `roi_alignment.csv` |
| 2 | `step2_bone.ipynb` | Bone tissue segmentation (GPU) | `{slide_id}_bone.tif` |
| 3 | `step3_cells.ipynb` | Cell detection: HoVer-Net (GPU) plus bone-surface distance mapping | `GT_nucdistmap.csv`, `hovernet_eval.csv` |
| 4 | `step4_evaluation.ipynb` | Compares the detected nuclei with the expert dots and removes slides that fail quality control (QC) | `hovernet_eval_FILTERED_QC1pass.csv` |
| 5 | `step5_training.ipynb` | Classifies each nucleus as an osteoblast or an osteocyte (applies the released classifier, or trains and validates a new one) | `classifier_metrics.csv`, `classifier_model.pkl` (released classifier: `classifier_parameters.yaml`) |
| 6 | `step6_statistics.ipynb` | Statistics: compile counts, GEE sex/age models, ground-truth-versus-classifier comparison (uses `donor_metadata.csv`) | `effect_sizes.csv`, `gee_comparison.csv` |

##### B.3.7 Hardware and GPU requirements

- **Summary:** Steps 1, 4, 5, and 6 run on a normal computer (CPU only). Steps 2 and 3 require a GPU (Table B.3). The GPU computer also needs an NVIDIA graphics driver and the NVIDIA Container Toolkit, which lets Docker use the GPU.

*Table B.3. Hardware and GPU requirements by step.*

| Step | GPU required | Constraint | Minimum hardware |
| --- | --- | --- | --- |
| 1 (ROI) | No | CPU only | 8 GB RAM |
| 2 (bone segmentation) | Yes | NVIDIA RTX 20 series (Turing architecture), the validated family: all masks in this study were produced on RTX 2080 Ti cards. The GTX 10 series (Pascal) is supported but was not used here (compute capability sm_75 or below). Newer generations (RTX 30 series, RTX 40 series, and Hopper) produce incorrect output without an error message, so the Step 2 notebook and the Slurm job script check the GPU and stop on them unless overridden | RTX 2080 Ti (11 GB of GPU memory, VRAM) |
| 3 (detection) | Yes | Validated on GPUs up to compute capability 8.6 (GTX 10 series, RTX 20 series, RTX 30 series (Ampere), and A100). The RTX 40 series (Ada, sm_89) was not tested, and Hopper (sm_90) is not supported; reads the scan at its native 0.2426 µm/pixel (pyramid level 0) without resampling, which matches the approximately 0.25 µm/pixel (40×) resolution of the PanNuke training images | 11 GB VRAM or more (validated on RTX 2080 Ti and GTX 1080 Ti) |
| 4 to 6 (analysis) | No | CPU only | 16 GB RAM |

#### B.4 Guide to viewing results in ASAP

ASAP is a free whole-slide image viewer in which the expert annotations were made [7]. It can show the OsteoVision results on top of a slide: the bone segmentation as a colored overlay, and the expert annotations and the classifier predictions as dots.

##### B.4.1 Open a slide

Install ASAP (https://github.com/computationalpathologygroup/ASAP/releases; version 2.2 was used here) and start it. Choose File, then Open, and select the slide (for example, `BONE_0235.mrxs`).

##### B.4.2 Show the bone segmentation

- **Open the mask.** With the slide open, click the Overlays tab on the left side of the window, click Open image for overlay, and select the slide’s tissue mask (`{slide_id}_bone.tif`). For the released dataset, the masks are in `precomputed_public/tissue_masks`; for your own images, they are in the Step 2 output folder.
- **Show the overlay.** Tick Enable visualization to show the mask as an overlay. ASAP applies the Label lookup table, which gives each tissue class its own color, and the Opacity box sets how strongly the overlay covers the H&E image.

- **Show bone only.** Click the S button next to LUT (lookup table) to open the LUT Editor (if its list is empty, click Reset all first). Keep only the rows 0, 1, 2, and 3, and add a last row with the value 1000. Row 2 is bone; rows 0, 1, and 3 are the background and other tissue classes (Supplementary Table S1). Make every row except 2 (bone) transparent: click the row’s color square and set its Alpha channel to 0. Click Ok and set Opacity to 1.
- **Switch back.** Untick Enable visualization to return to the H&E image.
- **Use the mask files as they are.** Masks that were rewritten with other software may not open in ASAP.

##### B.4.3 Show the expert annotations

In the Annotations tab, click Load and select the slide’s XML file from the annotations folder. The ROI rectangle, the osteoblast and osteocyte dots, and, where annotated, the osteoclast polygons appear, each in the color of its annotation group. Loading a file replaces the annotations already shown.

##### B.4.4 Show the detections and the classifier predictions

The pipeline stores the detections and the classifier predictions as JSON and CSV files, which ASAP cannot open. The script `tools/export_to_asap.py` in the code repository (inside the container, `/app/scripts/export_to_asap.py`) converts the classifier predictions of a slide into ASAP annotation files. The script needs the Step 5 output of the slide (Section B.2.2, or Step 5 of Section B.3). Open a terminal in the working folder of Section B.2.2 and run:

```
docker run --rm -v "$PWD:/work" docker.io/glkoons/osteovision-analysis:v1.5.1 python3 /app/scripts/export_to_asap.py --output-dir /work/output --slide BONE_0235
```

On Windows (PowerShell), write `"${PWD}:/work"` in place of `"$PWD:/work"`. For your own images, write your output folder followed by `:/work/output` in its place (for example, `C:/path/to/your/output:/work/output`).

The script writes three files for the slide to the folder `step5_classification/asap` in your output folder. `BONE_0235_predictions.xml` holds all classifier predictions in three groups: “Predicted osteoblasts”, “Predicted osteocytes”, and “Predicted osteocytes removed by hematoxylin filter”. `BONE_0235_osteoblasts.xml` holds the osteoblasts only. `BONE_0235_osteocytes.xml` holds the osteocytes and the osteocytes removed by the hematoxylin filter. Load one of these files as in Section B.4.3. Each nucleus appears as a dot in the color of its group. To export all slides at once, leave out `--slide` and the slide ID. Detections outside the inference zone are not classified and are not exported. They are the nuclei in the slide’s Step 3 detection file that do not appear in `predicted_nuclei.csv`, so they can be listed by subtracting one file from the other.

### Appendix C. Protocol for expert annotation

This appendix summarizes the written protocol that the annotators at iMerit followed (Methods §2.1), with its reference images. Annotation was done in ASAP, with one annotation group each for the ROI, osteocytes, osteoblasts, and osteoclasts.

**C.1 Reference appearances.** Osteoblasts form a single layer along the bone surface; flat bone-lining nuclei, often alongside parallel, hematoxylin-stained cement lines, are included. Osteocytes are nuclei embedded in lacunae within the bone matrix. Osteoclasts are multinucleated cells, often with purple cytoplasm on H&E, within depressions of the bone surface (Figure C.1A and B).

**C.2 Region of interest.** Open the slide and load the file that holds the annotation groups. Zoom into the reference section listed for that slide, select the rectangle tool, draw a rectangle around the whole section, and move it into the ROI group. Optional grid boxes help keep track of the areas already annotated.

**C.3 Osteocytes.** Select the dot tool and click on each osteocyte nucleus visible within the bone. Skip blurred areas. Select all osteocyte dots and move them into the Osteocytes group.

**C.4 Osteoblasts.** Repeat the dot annotation for osteoblast nuclei along the bone surface and move the dots into the Osteoblasts group (Figure C.1C).

**C.5 Osteoclasts.** Select the polygon tool, search near uneven or ragged bone surfaces, and outline each osteoclast so that all of its nuclei lie within the polygon. Move the polygons into the Osteoclasts group (Figure C.1D).

**C.6 Review and save.** Zoom out and review the ROI for missed areas, then save the annotations as an XML file in the annotations folder and mark the slide as done in the annotators’ tracking list.

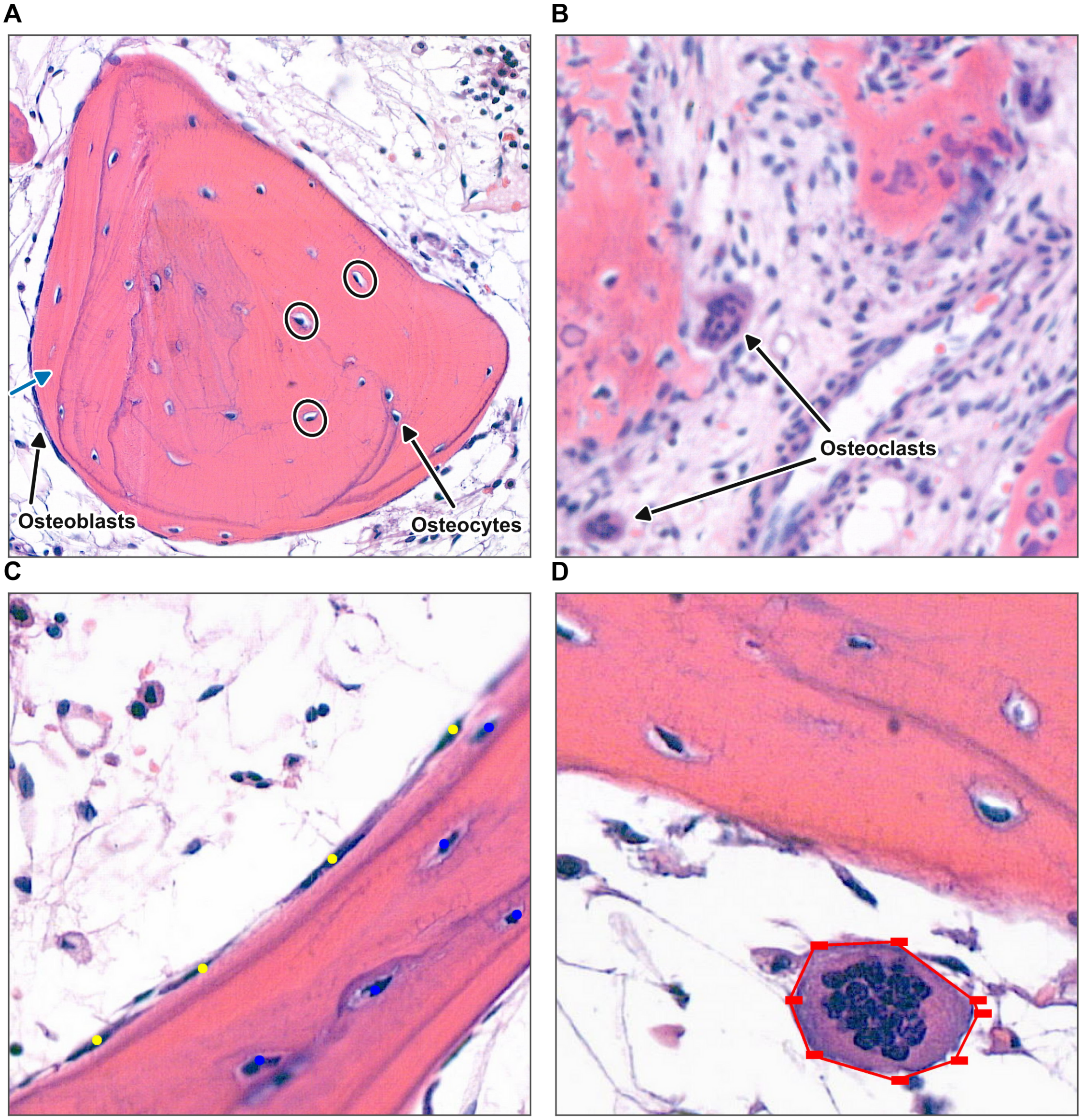


#### Figure C.1: Reference appearances and example annotations from the protocol

*Reference images from the annotation protocol, on H&E. (A) A trabecula with osteoblasts along the bone surface and osteocytes within the matrix (black arrows). Circles mark three osteocyte lacunae, and the blue arrow marks the bone surface with a cement line. (B) Osteoclasts (arrows), which are multinucleated cells at the bone surface. (C) Example dot annotations: osteoblasts in yellow along the bone surface and osteocytes in blue within the matrix. (D) Example osteoclast annotation: a polygon (red) drawn around a multinucleated cell so that all of its nuclei lie inside it. The annotation colors in C and D are those of the protocol and differ from the cell-type colors of the other figures.*
